# How are phytopathogenic fungi distributed across hosts and ontogeny? Implications for their role in forest diversity maintenance

**DOI:** 10.64898/2026.12.09.771904

**Authors:** Erin R. Spear, Blaine D. Martin, Laurel J. Schmidt, Chloe N. Insler, María T Sosa Belendez, Javier O. Ballesteros, Joseph J.W. Sertich

## Abstract

- Phytopathogens may maintain tropical forest diversity by preventing any tree species from dominating. A key assumption of the Janzen-Connell Hypothesis (JCH) postulates host-specific pathogens are more likely to harm seedlings beneath a conspecific adult. However, few studies have explored whether, and which, adult trees are reservoirs of disease for understory juveniles.
- We evaluated pathogen sharing between adults and juveniles of three tree species in a tropical forest in Panama. We cultivated fungi from symptomatic adult canopy and understory juvenile leaves, molecularly determined taxonomy and operational taxonomic units (OTUs), and assayed their pathogenicity and thermal response. Finally, we quantified disease severity in both strata.
- All 40 OTUs observed more than twice infected two or more hosts and tree identity did not significantly influence pathogen community composition. Canopy trees and understory juveniles share dominant pathogens but differences in relative abundances and OTU turnover result in distinct pathogen communities. Thermal performance and tolerance did not differ between canopy- and understory-derived isolates, suggesting temperature does not drive compositional dissimilarity.
- Collectively, our results suggest foliar pathogens are multi-host and adults share pathogens with con- and heterospecific seedlings, meaning the identity of overstory adults does not influence a seedling’s foliar pathogen community, contradicting the JCH.

## Introduction

How tree species intensely competing for limited resources coexist in diverse tropical forests remains a key ecological question. Fungal pathogens of plants, and the diseases they cause, are ubiquitous in tropical forests, and as ’killers’, ’castrators,’ and ’debilitators,’ they influence plant competition directly and indirectly (Burdon, 1991; Alexander & Holt, 1998). Pathogens are thought to promote local plant diversity by responding to host density, exerting conspecific negative distance- and density-dependent effects, and preventing dominance (Janzen, 1970; Connell, 1971). Under the Janzen-Connell hypothesis (JCH), host-specialized pathogens are thought to accumulate in and around adults. Together with distance- and density-dependent transmission, this increases the likelihood of pathogen spread from parents to nearby, densely clustered conspecific seedlings. Seedlings are highly vulnerable to mortality and their survival strongly influences forest communities (Alvarez-Clare & Kitajima, 2008; Comita *et al*., 2010; Mangan *et al*., 2010; Green *et al*., 2014; Spear *et al*., 2015). Seedling density is generally confounded with distance from the parent tree. Thus, while more seeds and seedlings are initially present near the parent, their chances of survival are reduced. This prevents competitive exclusion and facilitates the establishment of heterospecific individuals. Spatiotemporal patterns of plant communities are generally consistent with this pattern (Comita *et al*., 2014), but do not explicitly identify the mechanisms. Experiments using fungicide and sterilized soil suggest that fungal pathogens are responsible. Yet, our understanding of the ecology and epidemiology of fungal pathogens remains incomplete, and knowledge gaps are intimately tied to key assumptions underlying the JCH (Fig. **1**).

**Fig. 1.**
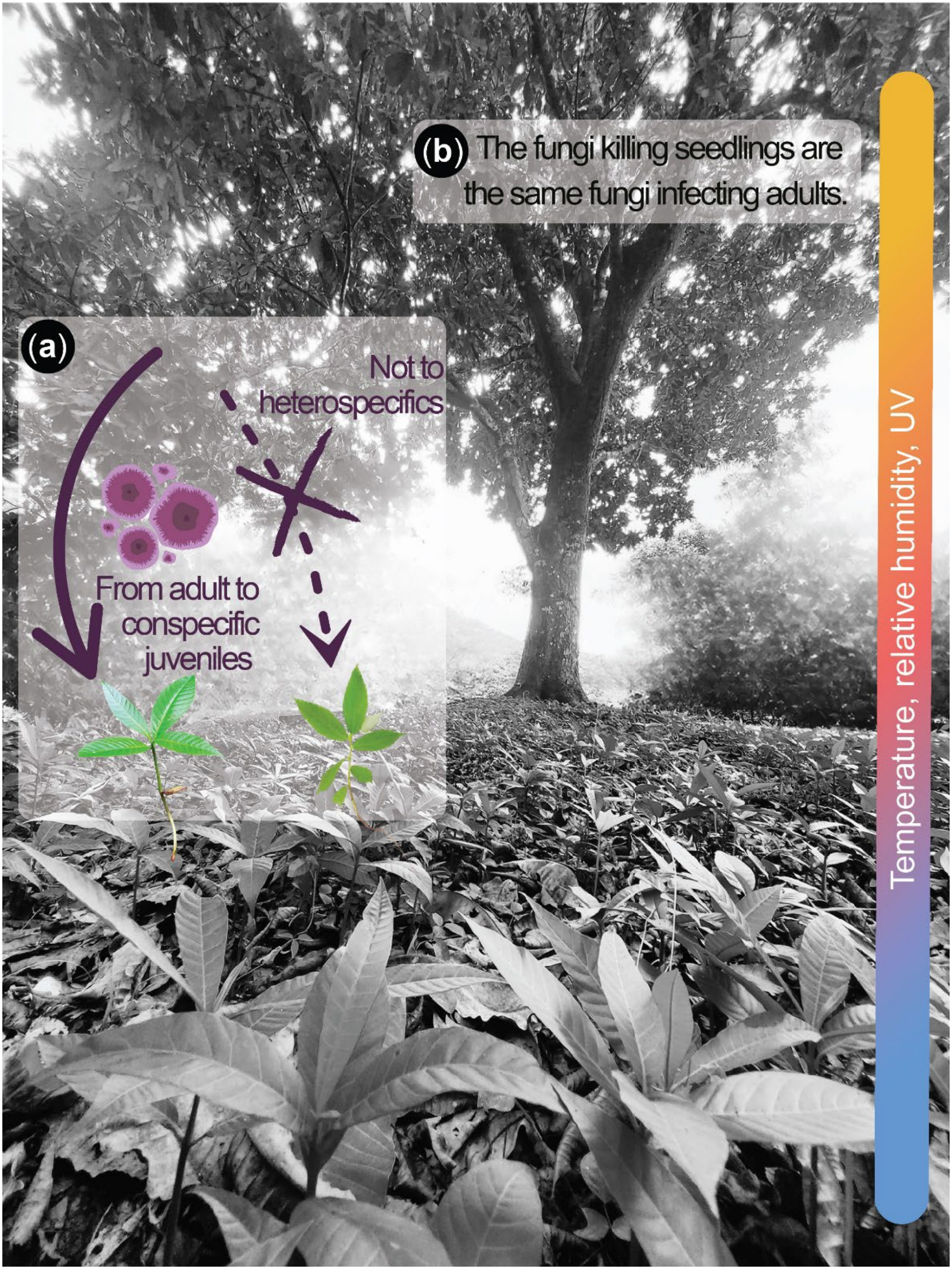
JCH assumes overstory adults negatively impact juvenile conspecifics (a), but not juvenile heterospecifics, through the transmission of host-specific pathogens. Additionally, it assumes adults and juveniles are impacted by a common suite of pathogens (b). For foliar pathogens, this implies that understory and canopy leaves are infected by the same fungi despite abiotic gradients spanning forest strata that likely influence the fungi present and their interactions with plants.

First, JCH assumes that diseases spill from an adult to its juveniles but not to juveniles of other species (Fig. **1a**). That implies the pathogens are host specialists, harming one species or clade. Yet, pathogens exhibit a continuum of specificities (Barrett *et al*., 2009). At the global scale, fungal richness, including that of plant pathogens and arbuscular mycorrhizal fungi (AMF), is driven by climatic and edaphic factors, not plant diversity (Tedersoo *et al*., 2014). This pattern is consistent with phytopathogens exhibiting relatively nonspecific associations with plants. Moreover, selection may favor the ability to infect diverse hosts when pathogens have undirected dispersal and inhabit species-rich communities where individual hosts are rare or patchily distributed (May, 1991). In diverse lowland tropical forests, tree species can average 0.3–0.6 individuals per hectare and the plant community is often phylogenetically overdispersed (Hubbell & Foster, 1986; Pearse *et al*., 2013). Additionally, many fungal pathogens are passively dispersed by wind, rain, and infected tissue and cannot intentionally move toward a host or favorable site (Agrios, 2005). Few studies have explored which adult trees (hetero- vs. conspecific) are reservoirs of disease for understory juveniles (Schweizer *et al*., 2013).

Second, JCH assumes that the pathogenic fungi infecting adults are the same fungi harming juveniles (Fig. **1b**). However, the link between adults as reservoirs and juvenile mortality remains ambiguous, as most studies focus on disease epidemiology for understory individuals accessible from the forest floor (Gilbert, 1995; Schweizer *et al*., 2013). For foliar pathogens, pathogen sharing between adults and juveniles assumes that leaves in different forest strata are infected by the same suite of fungi despite abiotic and biotic gradients. Generally, tropical forests have tall, multilayered and structurally complex canopies. Canopies intercept solar radiation, airflow, and precipitation, creating strong gradients in temperature, ultraviolet (UV) and photosynthetically active radiation, and relative humidity from the forest floor to the canopy (Parker, 1995; Gora *et al*., 2019; Looby *et al*., 2020; De Frenne *et al*., 2021). On average, the surface of sunlit canopy leaves in PNM is ∼27°C, but can reach 48°C (Krause *et al*., 2010; Rey-Sanchez *et al*., 2016). The conditions of the exposed canopy are also temporally dynamic daily and seasonally, while the understory has a relatively stable microclimate, with consistently lower solar radiation, wind, and daytime temperatures, and higher relative humidity and nighttime temperatures (Parker, 1995; De Frenne *et al*., 2021). To cope with high irradiance, evaporative demand, and UV, and to minimize mechanical damage during storm events, canopy leaves are generally smaller, with thicker cuticles, higher stomatal densities, and higher concentrations of phenolics and tannins than understory leaves (Dominy *et al*., 2003). These abiotic and biotic differences have the potential to influence the fungi present and their interactions with plants.

Across abiotic gradients, species distributions are thought to be shaped, in part, by a competition–tolerance trade-off, whereby stress-tolerant species tend to be weaker competitors under milder conditions. Thus, local communities are assembled from the regional pool through environmental filtering at the harsh end and competition at the benign end (stress-dominance hypothesis; Weiher & Keddy, 1995; Swenson & Enquist, 2007). Necrotrophic and hemi-biotrophic pathogens often persist in dormant states outside plant tissue, germinating when a suitable host is encountered, and can grow and complete their life cycles independent of a living host as facultative saprotrophs (Agrios, 2005). During the endophytic phase, hosts actively and passively mediate the temperature, UV, and moisture conditions experienced by the fungi (Wang *et al*., 2012; Drake *et al*., 2018). But during external phases, fungi must be able to withstand direct environmental stress. Canopy conditions may select for fungal taxa with traits that allow them to persist and disperse under elevated temperatures and UV and desiccation risk (Crandall *et al*., 2020). Conversely, fungal–fungal competition may play a greater role in community composition in the buffered, relatively stable microclimate of the understory. Dispersal limitations may also shape canopy and understory pathogen communities. Wind-dispersed spores may not readily travel from the canopy to the understory. Yet, infected senescent leaves may fall farther than spores and deposit actively growing hyphae on the forest floor (Nelson *et al*., 2020). Rainfall percolating through the strata may also transport pathogens from the canopy to the understory (Crandall *et al*., 2020). With reduced wind in the understory, splash dispersal may become relatively more important in disease transmission and seedling leaves may be more likely to be infected by soilborne pathogens than pathogens infecting adult leaves (Madden, 1997; De Frenne *et al*., 2020). Combined effects of microclimatic niche differentiation and dispersal limitation may lead to spatial turnover and differences in the relative abundances of phytopathogens between the canopy and understory.

Contrasting biotic and abiotic conditions may also influence the incidence and severity of disease caused by pathogens shared between adult canopy and juvenile understory leaves. Theoretical and empirical work suggests impacts from fungal pathogens are greater in wetter, darker, and less abiotically variable areas, as microclimate strongly regulates fungal dispersal and infection success, and host susceptibility to disease (Givnish, 1999; Augspurger & Kelly, 1984; Bradley *et al*., 2003; Gilbert, 2005; Barrett *et al*., 2009; Hersh *et al*., 2012; Swinfield *et al*., 2012; Spear *et al*., 2015). Most pathogenic fungi require high relative humidity and extended leaf wetness for spore germination and penetration through open stomata or directly through the epidermis (Bradley *et al*., 2003; Rowlandson *et al*., 2015). Additionally, optimal temperatures are critical for sporulation, spore germination, and appressorium formation, facilitating entry into leaf tissue and disease development (Guyader *et al*., 2013; Velásquez *et al*., 2018).

We tested two critical assumptions of the JCH: (1) that diseases spill from an adult to conspecific juveniles but not to heterospecific juveniles, tied to some degree of pathogen host specialization; and (2) that the fungi harming juveniles also infect adults, despite ontogenetic trait differences and contrasting abiotic conditions in the understory and canopy (Fig. **1**). To test these assumptions, we cultivated and molecularly identified 543 fungi inhabiting symptomatic adult canopy and juvenile understory leaves of three tree species in the seasonally dry tropical forest of Parque Natural Metropolitano, Panamá. We assayed pathogenicity and thermal tolerance and performance of a subset of the fungi. Additionally, we explored whether a gradient in disease severity spans forest strata by quantifying foliar disease for adult canopy and understory juvenile leaves. We had five interlinked hypotheses: (1) lowland tropical forests support diverse fungal pathogen communities; (2) the pathogens are predominately multi-host; (3) most taxa occur across forest strata, but there is spatial variation in relative abundance for those widespread taxa and restricted distributions for other taxa; (4) thermal performance and tolerance is correlated with pathogen occurrence in the understory and canopy; and (5) disease severity is greatest under environmental conditions favorable to pathogen performance.

## Materials and Methods

### Study site and species

Over two annual intervals (2022, 2023), we collected leaves with pathogen damage from the canopy and understory of the seasonally dry, semi-deciduous, lowland tropical forest surrounding the Smithsonian Tropical Research Institute (STRI)’s canopy access crane (boom ∼65 m aboveground, radius 65 m; Potain MCT205-2C-10T), in the eastern edge of Parque Natural Metropolitano (PNM) in Panama City, Panama (8°59’39.9”N 79°32’34.8”W; Supporting Information Fig. **S1a**; Paton, 2026). PNM receives an average of 1925.8 mm of rain annually, with a pronounced dry season typically from mid-December through April (Paton, 2026).

Within the 1-ha forest dynamics plot beneath the crane, 44 tree species had individuals with a diameter at breast height >10 cm as of 2023 (ForestGEO, 2024). The three focal tree species, *Anacardium excelsum* (Anacardiaceae, Sapindales), *Luehea seemannii* (Malvaceae, Malvales), and *Castilla elastica* (Moraceae, Rosales), are locally abundant and are the only tree species with more than five adult canopy individuals accessible from the crane (Table **S1**; Fig. **S1b,c, f–j**). Juveniles and adults were opportunistically and haphazardly sampled around the crane on each sampling date (Fig. **S1e**). *C. elastica* is over four times as abundant as *A. excelsum* and *L. seemannii* and we struggled to find understory trees of the latter two (Table **S1**). Thus, we focused our efforts on leaves from canopy trees and newly germinated (<1-year-old) understory seedlings, and we only isolated fungi from leaves of understory trees in 2022. In the dry season, *L. seemannii* and *A. excelsum* are semi-deciduous while *C. elastica* are completely deciduous (Kitajima *et al*., 1997). Seedlings of all three species germinate in early-to-mid wet season. Thus, we sampled in the late wet season (August–October) to coincide with newly germinated seedlings and the wet conditions critical for disease development, while allowing sufficient time for pathogen accumulation in adult leaves (Pipenbring *et al*., 2015).

### Isolation of foliar pathogens

Fungi were isolated from 353 symptomatic leaves of understory juveniles and adult canopy trees of the three focal tree species. Additionally, we isolated fungi from leaves inoculated during our pathogenicity assays. To target pathogenic fungi, we excised tissue (∼4 mm^2^) from the advancing disease margin. Excised pieces were surface sterilized in 70% EtOH followed by 10% household bleach (60 s each) and plated on Malt Extract Agar amended with 0.02% (w/v) chloramphenicol antibiotic (MEA+C) to prevent bacterial growth (Spear & Mordecai, 2018; Spear & Broders, 2021). Surface sterilization was confirmed by pressing a subset of the sterilized leaf segments onto MEA+C and observing no microbial growth after seven days. Morphologically distinct hyphae were isolated into axenic culture, resulting in 543 isolates (maintained by Spear at STRI). This produced 543 isolates, 221 from adult canopy leaves and 322 from juvenile understory leaves (Table 1). The unequal representation resulted from the inclusion of isolates from understory tree leaves in the category juvenile understory (45 of the 322 isolates) and higher isolate richness per leaf piece from juvenile understory leaves.

**Table 1.** Number of isolates, observed and estimated (iChao1 index) OTU richness, Fisher’s α diversity, and community specialization for each host and ontogenetic stage.

|  |  |  | **Richness** |  | **Diversity** | **Specialization<sup>1</sup>** |  |  |  |  |  |
|  |  | **Num. of isolates** | **Obs.** | **Est.<br>(95% CI)** | **Fisher’s α** | **d'<sup>1</sup>** | **Null mean d'** | **Null d' SD** | **SES** | ***P*** | ***P*<sub>BHadj</sub>** |
|---|---|---|---|---|---|---|---|---|---|---|---|
| **Host** | *A. excelsum* | 170 | 56 | 177<br>(108, 338) | 29.1 | 0.14 | 0.12 | 0.02 | 1.02 | 0.30 | 0.44 |
|  | *L. seemannii* | 174 | 54 | 76<br>(62, 115) | 26.8 | 0.13 | 0.12 | 0.02 | 0.73 | 0.44 | 0.44 |
|  | *C. elastica* | 199 | 65 | 173<br>(119, 280) | 33.6 | 0.15 | 0.10 | 0.02 | 2.64 | **0.016** | **0.048** |
| **Ontogenetic stage** | adult canopy | 221 | 67 | 134<br>(107, 180) | 32.7 | 0.23 | 0.10 | 0.02 | 7.14 | **0.002** | **0.002** |
|  | juvenile understory | 322 | 66 | 117<br>(91, 169) | 25.1 | 0.25 | 0.12 | 0.02 | 7.12 | **0.002** | **0.002** |

<sup>1</sup>Community specialization metrics include: d′ (standardized specialization index), the mean and standard deviation (SD) of d′ values generated from null model simulations, the standardized effect size (SES) of the observed d′ relative to the null distribution, the probability of obtaining the observed or more extreme value under the null model (unadjusted *P* and the Benjamini–Hochberg adjusted *P*-value controlling for multiple comparisons, *P*BHadj). The specialization index d' quantifies the extent to which an OTU associates with a particular host or ontogenetic stage relative to random associations (Dormann, 2011; 0 = perfect generalist, 1 = perfect specialist). Positive and negative SES values indicate greater and lower specialization than expected under the null model, respectively, and larger absolute SES values indicate stronger departures from randomness. SES values greater than two and P-values ≤0.05 (bold font) indicate a significant deviation from expectations for random community composition.

### Estimated taxonomic placement of pathogens

Molecular identification of the fungi included bidirectional Sanger sequencing of the nuclear ribosomal internal transcribed spacer (ITS) region. For each isolate, we extracted genomic DNA from mycelium using REDExtract-N-Amp Tissue PCR Kit (Sigma-Aldrich, Inc., Saint Louis, MO, USA). We amplified and sequenced the ITS region, using the primer pairs ITS5 and ITS4 (White *et al*., 1990). For amplification, thermal cycling conditions followed U’Ren *et al*. (2010). PCR products were visualized on a 1.5% agarose gel stained with GelRed (Biotium, Hayward, California, USA), purified using ExoSAP-IT Reagent (Applied Biosystems, Waltham, MA, USA) and sequenced bidirectionally by STRI’s molecular facility. Bidirectional reads were assembled and manually edited in Geneious Prime v.2024.0.2 and Sequencher v.5.4.6.

We then assigned isolates to operational taxonomic units (OTUs) and estimated their lowest taxonomic placements. Edited consensus sequences were assigned to OTUs based on 99% sequence similarity over a minimum overlap of 100 bp in Sequencher. Each OTU was given a unique alphanumeric code. We acknowledge the limitations of the ITS barcode and a single similarity threshold. In some cases, even stringent sequence similarity thresholds lump multiple distinct species into a single OTU; in other cases, isolates representing a single fungal species are erroneously split into multiple OTUs (Lücking *et al*., 2020). We used 99% for the sequence similarity threshold because it allows for ≤1% sequencing error, 97–98.5% is often too relaxed for species delimitation, and a stringent similarity threshold that splits rather than lumps is a more conservative approach when assessing host and habitat specificity (Nilsson *et al*., 2008; Higgins *et al*., 2011; Lücking *et al*., 2020). We estimated the taxonomic placements of the isolates by querying them against the well-curated, fungal-specific UNITE database (Abarenkov *et al*., 2024) and GenBank (detailed in Methods **S1**). Taxonomic assignments represent estimates because there are geographic and taxonomic gaps in reference databases (Hofstetter *et al*., 2019; Lücking *et al*., 2020). Sequence data are available in the NCBI GenBank database (PZ390895– PZ391136, PZ581282–PZ581582).

### Pathogen community composition and associations

To characterize the foliar pathogen community, we: (1) assessed sampling efficacy using taxon accumulation curves; (2) used observed richness to estimate true richness with Chao indices, which account for undetected taxa in highly diverse assemblages (Chao & Chiu, 2016); (3) plotted rank abundance distributions; and (4) described diversity with Fisher’s α index (Fisher *et al*., 1943). We then evaluated pathogen community similarity across ontogeny, which covaries with vertical stratum, and tree species by (1) assessing overlap in OTUs and (2) using Permutational Multivariate Analysis of Variances (PERMANOVAs, 999 permutations, main and interactive effects of each factor). To ensure significant PERMANOVA results reflected distinct group centroids rather than unequal within-group variability, we concurrently tested for homogeneity of multivariate dispersions. We visualized differences in community composition across groups using nonmetric multidimensional scaling (NMDS), bipartite plots, and Venn diagrams. Community dissimilarity matrices for PERMANOVA, tests of multivariate dispersion, and NMDS were calculated using the abundance-based Chao-Jaccard index (Chao *et al*., 2005; Oksanen *et al*., 2024). A unique community was defined as the pathogens isolated from a specific host, ontogenetic stage, and sampling month.

To assess whether foliar pathogens specialize on a host or ontogenetic stage, and whether a host or ontogenetic stage supports a specialized community of pathogens, we calculated the weighted specialization index *d’*, which quantifies the degree to which a species or group deviates from random associations (Blüthgen *et al*., 2006; Dormann, 2011). For a given OTU, d′ compares its observed host or ontogenetic stage associations to those expected from the marginal totals, preventing OTUs from appearing specialized simply because they occur frequently on heavily sampled hosts or ontogenetic stages. To assess whether an OTU or group exhibited greater or lower specialization than expected by chance, we compared the observed d′ to a null distribution generated by 1,000 randomizations of the interaction matrix, with the original interaction frequencies of each partner preserved but the interactions randomly redistributed. The mean and standard deviation of d′ values generated from null model simulations were used to calculate standardized effect size (SES) of the observed d′ relative to the null distribution.

Additionally, we calculated the probability of obtaining the observed d′ or a more extreme value under the null model (unadjusted *P* and the Benjamini–Hochberg adjusted P-value controlling for multiple comparisons, P_BHadj_). All fungal OTUs were included in the interaction matrix; however, d′ is not reliably estimated for rare OTUs because limited observations cannot distinguish true specialization from chance associations.

### Experimental assessments of pathogenicity

We experimentally assessed the pathogenicity of 215 of the 242 fungal isolates cultivated from symptomatic leaves collected in 2022 (Fig. **S3**). We inoculated each isolate onto leaves of the tree species from which it was derived in a screened shadehouse in Gamboa, Panama (9°7’9.87”N, 79°42’4.96”W). Plants were grown from seeds collected in PNM. Inoculations were blind, with inoculum taxonomic identity determined after all pathogenicity assays were completed. Shadehouse light levels were slightly higher than in the understory of a similarly aged, seasonally dry forest near PNM, and shadehouse air was ∼0.5–1.5°C warmer and ∼3–6% less humid than air above the PNM forest canopy (Table **S2**).

For the pathogenicity assays, we secured caps filled with MEA+C that were either colonized by a single fungal isolate or uncolonized (controls) to mature, healthy leaves using aluminum clips (10 replicates per treatment across 10 unique plants; Fig. **S3c-e**). To efficiently screen 215 isolates, we harvested leaves seven days post treatment. Damage was not quantified or compared between treatments. It was generally minimal, likely due to the short duration of each assay, lower shadehouse humidity relative to the forest, and because some assays were conducted during an abnormally intense dry season (Table S2; Paton, 2026; Guyader *et al*., 2013). To evaluate an isolate’s infectivity, tissue was excised from the advancing margin of disease, or the point where the cap was attached when no disease was visible, surface sterilized, and plated on MEA+C (Fig. **S3f**). Fungi emerging from inoculated and paired control leaf pieces were compared morphologically to the original inoculum (Fig. **S3g,h**). We considered emerging hyphae morphologically consistent with the isolate inoculated onto the leaves to be successful infections and isolates that infected ≥60% of inoculated leaf pieces pathogenic (Fig. **S3g**). During a pilot study, we confirmed the accuracy of our morphology-based identifications by molecularly identifying a subset of fungi emerging from inoculated leaves.

### Quantification of foliar disease severity across strata

To determine whether there is a disease gradient across forest strata, we collected leaves from *C. elastica* trees in the canopy and at two understory heights (1–3, 3–5 m aboveground) late in the rainy season (October 31, 2022; 10 leaves per individual, 8 individuals per stratum). Sampled understory trees were beneath the crowns of the sampled canopy individuals. Total leaf area and area with disease were quantified from digital images using ImageJ, with severity calculated as the proportion of diseased pixels per leaf (following Pride *et al*., 2020; Schneider *et al*., 2012; Fig. **S4**). We modeled the proportion of diseased tissue plus 1e^-5^, to avoid zero values, as a function of forest stratum using a generalized linear mixed model (GLMM), with tree included as a random intercept to account for non-independence among leaves from the same individual. The model assumed a beta error distribution with a logit link function. Pairwise comparisons among strata were conducted using estimated marginal means from the fitted model with Tukey adjustment for multiple comparisons. Pairwise estimates are reported on the response scale.

### Fungal thermal performance and tolerance

To explore potential relationship between thermal response and stratum origin, we measured growth and mortality of 53 fungal isolates from symptomatic adult canopy and understory juvenile leaves of *A. excelsum* at five temperatures (23–44°C), using an incubated chamber. Temperatures spanned minimum understory ambient to sun-exposed canopy leaf surface (Krause *et al*., 2010; Paton, 2026). We included three replicates per isolate at each temperature; for each, an agar plug was aseptically excised from the original axenic culture and placed in the center of an individual petri dish of MEA+C (Fig. **S5a**). For each trial, the incubator was pre-heated, light was excluded, and replicates were haphazardly arranged to minimize effect of within-incubator temperature variation. Lower temperatures required shorter trials to measure rapid growth before hyphae reached the edge of the petri dishes, while extended incubation was required at higher temperatures for measurable growth (3-7 days). At each trial’s end, dishes were photographed, and area of radial mycelial growth was measured in ImageJ. Replicates lacking radial growth from the plug were recorded as zero and maintained at 23°C under a 12:12 light/dark cycle for seven days to assess survival. Growth rate was calculated by dividing area of growth by trial duration. To explore whether stratum origin, temperature, and their interaction predict growth rate and survival, we fit linear mixed-effects models (LMMs) and Bayesian generalized linear mixed-effects models with a binomial error distribution and logit link function (Bayesian GLMMs), respectively. Isolate was included as a random effect in both models. We treated temperature as a categorical factor to remove assumptions about linearity or curve shape and allow each temperature to behave independently.

### Analyses and figure production

We used R v.4.4.1 for analyses and figure production (R Development Core Team, 2024); specifically, packages: BiodiversityR (Kindt & Coe, 2005), bipartite (Dormann *et al*., 2008), blme (Chung *et al*., 2013), car (Fox & Weisberg, 2019), dplyr (Wickham *et al*., 2023), emmeans (Lenth, 2024), fossil (Vavrek, 2011), ggplot2 (Wickham, 2016), glmmTMB (Brooks *et al*., 2017), lme4 (Bates *et al*., 2015), lmerTest (Kuznetsova *et al*., 2017), pheatmap (Kolde, 2019), SpadeR (Chao *et al*., 2016), stringr (Wickham, 2023), tidyr (Wickham *et al*., 2024), vegan (Oksanen *et al*., 2024), and VennDiagram (Chen, 2022).

## Results

### Community of foliar pathogens

A diverse community of fungi is associated with symptomatic canopy adult and understory juvenile leaves of the three focal tree species (Fisher’s α index = 33.86). The 543 fungal isolates from 353 leaves represent 96 operational taxonomic units (OTUs), with an iChao1 estimated OTU richness of 168 (95% CI = 137, 220). Together, the estimated richness and rank abundance curve suggest substantial undetected diversity primarily driven by rare taxa and uneven species abundances. Concordantly, the accumulation of OTUs was non-asymptotic, indicating incomplete sampling of the community (Fig. **S6a**). Forty OTUs were observed at least three times (hereafter referred to as multiton OTUs) and 56 OTUs were rare, observed once or twice (Fig. **S6b**). Conclusions about host or ontogenetic stage specificity should only be based on the 40 multiton OTUs, which include the majority (87%) of isolates. Fourteen OTUs were observed more than 10 times and comprised 61% of all isolates. Nearly all isolates are Ascomycota (99.8%), primarily Sordariomycetes (93.9%) and the remainder Dothideomycetes (5.7%), Saccharomycetes (0.2%), and Exobasidiomycetes (0.2%) (Table **S3**). The most frequently isolated genera include *Colletotrichum*, *Diaporthe*, and *Pseudopestalotiopsis*. Using shadehouse-based experiments, we confirmed pathogenicity for 68% of isolates inoculated onto leaves of the tree species from which they were derived. The genera with pathogenic isolates include *Arthrinium*, *Calonectria*, *Colletotrichum*, *Cylindrocladiella*, *Diaporthe*, *Fusarium*, *Lasiodiplodia*, *Neopestalotiopsis*, *Nigrospora*, *Paramyrothecium*, *Pestalotiopsis*, *Pseudopestalotiopsis*, and *Xylaria*.

### How are pathogens distributed across hosts?

A given tree species is infected by numerous pathogens (Table **1**; Fig. **2a**). Each of the three hosts interacted with more than half of all OTUs (normalized degree = 0.56–0.68). Observed and estimated OTU richness and diversity were greatest for the best-sampled and most abundant species, *C. elastica* (Table **1**). The foliar pathogen community of *L. seemannii* had the lowest richness (Table **1**).

**Fig. 2.**
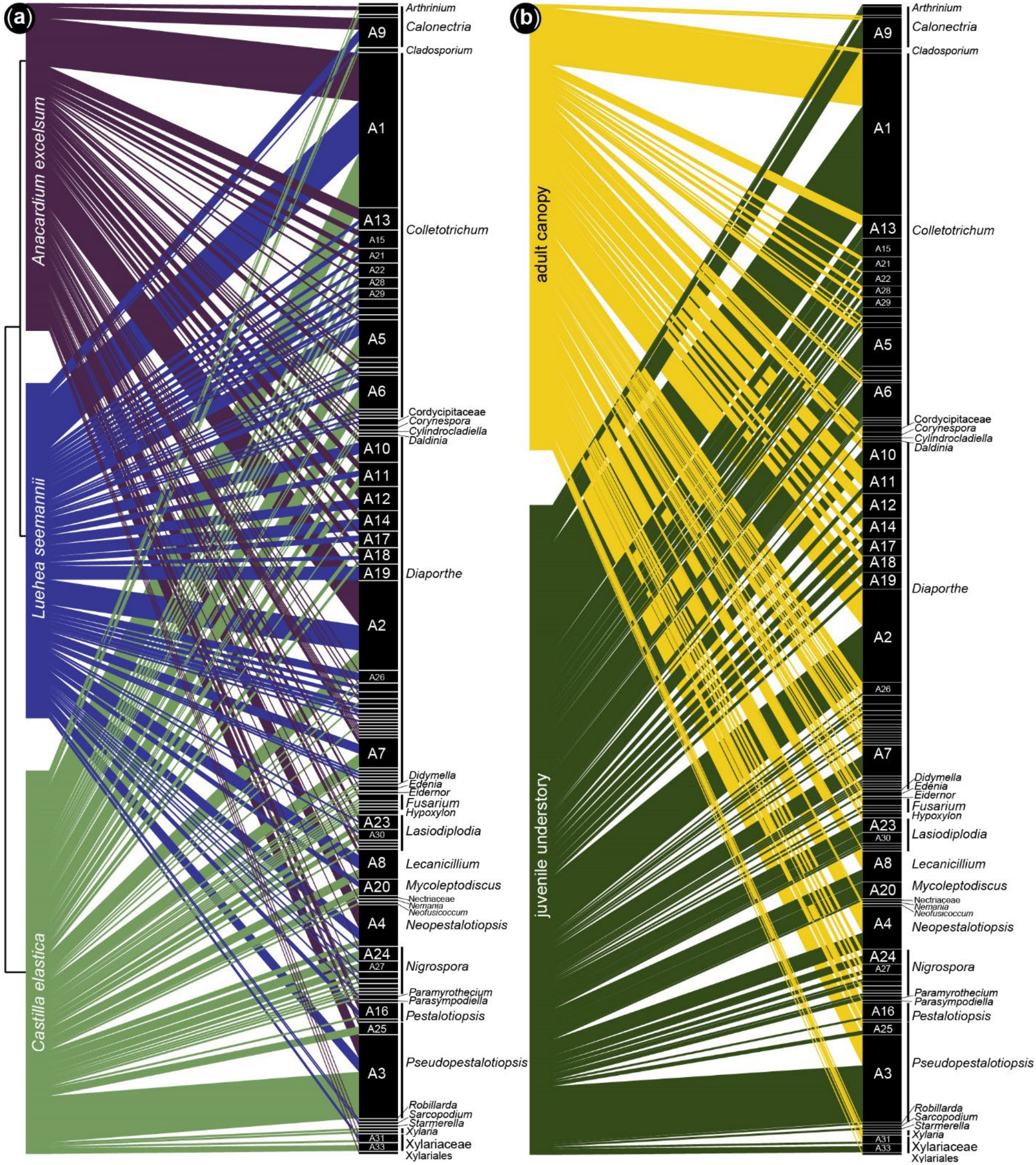
Bipartite plots depicting the observed host and ontogenetic stage associations of the 96 fungal operational taxonomic units (OTUs). Tree species (left) are arranged by their phylogenetic relationships (a). Host and ontogenetic stage box heights are proportional to the number of unique fungal isolates cultivated from symptomatic leaves. OTUs (right) are grouped by their estimated taxonomic placement, with box heights proportional to number of isolates per OTU. OTUs observed five or more times are labeled with their unique alphanumeric code. The width of each connecting line is proportional to the number of times an OTU was isolated from a host (a) or ontogenetic stage (b).

Tree species share foliar pathogens, and common pathogens associate with all three tree species but their relative abundances vary across hosts (Fig. **2a**). All 40 multiton OTUs infected multiple tree species and 70% infected all three hosts (Table **S4;** Fig. **2a**). The most frequently isolated fungal OTU, *Colletotrichum* A1 (80 isolates), infected hosts in relatively equal proportions (Fig. **2a**). Based on the d’ index, which quantifies deviation from random partner use while accounting for sampling intensity (0 = no specialization, 1 = perfect specialization), the 40 multiton OTUs show low specialization (max d’ = 0.18 for *Diaporthe*-A19, average d’ = 0.05; Table **S4**; Blüthgen *et al*., 2006; Dormann, 2011). After the multiple comparisons correction, none of the OTUs were significantly more host specialized or generalized than expected by chance (Table **S4**).

In addition to sharing individual pathogens, the three hosts have compositionally similar pathogen communities. Pairwise estimated community similarity is high, ranging from 0.86 to 1 (Table **S5**). Based on the group centroids of the multivariate space, pathogen community composition is not significantly influenced by host identity (PERMANOVA: F_2,12_ = 1.64, R^2^ = 0.151, *P* = 0.187; Fig. **3a**). The communities had similar dispersion (average distance to median: *A. excelsum* = 0.27, *C. elastica* = 0.30, *L. seeemanii* = 0.33; F_2,15_ = 0.234, *P* = 0.79; Fig. **3a**). Concordantly, all three hosts exhibited low pathogen community specificity (d′ = 0.13–0.15), suggesting that each interacted broadly with the focal tree species. However, the community of *C. elastica* was more specialized than expected by chance (Table **1**).

**Fig. 3.**
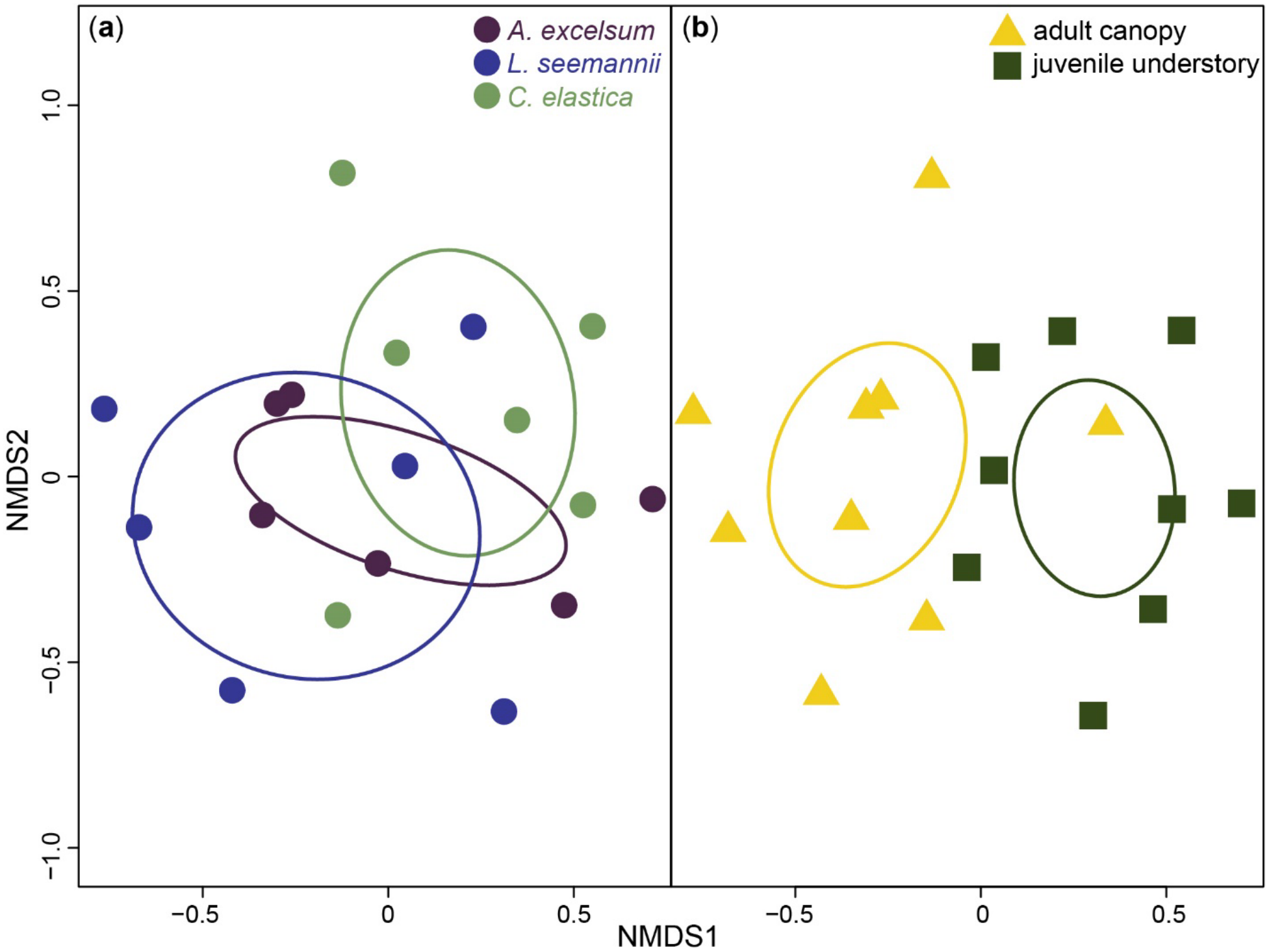
Foliar pathogen community composition does not significantly differ across the three tree species (a; PERMANOVA: F_2,12_ = 1.636, R^2^ = 0.151, *P* = 0.187), but community composition diverges ontogenetically and structurally between canopy adults and understory juveniles (b; F_2,12_ = 5.133, R^2^ = 0.237, *P* = 0.001). Spatial proximity of points within the Nonmetric Multidimensional Scaling (NMDS) plot reflects compositional similarity (k = 2, stress = 0.22). Each point represents the fungi observed for a given host and ontogenetic stage in a given collection month. Ellipses representing 95% confidence intervals are overlaid around each factor centroid.

Host affinity can be detected when host use frequency is greater than expected based on sampling intensity and/or the relative abundance of the host. While none of the OTUs exhibit host specialization based on the number of hosts infected or the observed d’ index, comparisons with null expectations suggest six OTUs show host affinity (Table **S4**). *Pseudopestalotiopsis*-A3 (43 isolates from 3 hosts) was disproportionally isolated from the most abundant and best-sampled host *C. elastica* (d′ 0.04 vs. d′_null_ ± SD_null_ = 0.01 ± 0.01, SES = 3.43, *P* = 0.026, P_BHadj_ =0.80), as was the only other *Pseudopestalotiopsis* (A25) observed though its d′ value does not differ from the null expectation (6 isolates from 2 hosts; Tables **S1**, **S4**; Fig. **2a**,). *Diaporthe* OTUs A2 (46 isolates, all 3 hosts), A14 (10 isolates, 2 hosts), and A19 (8 isolates, 2 hosts) appear to have an affinity for *A. excelsum* and *L. seemannii* over *C. elastica* (Table **S4**; Fig. **2a**). This host use pattern is consistent across the *Diaporthe* OTUs (Fig. 2A). A *Neopestalotiopsis* (A4) and a *Colletotrichum* (A5) were both isolated from all three hosts but not did utilize the hosts in equal frequencies; A4 was disproportionately isolated from *A. excelsum* and *L. seemannii* while A5 was rarely isolated from *A. excelsum* (Table **S4**; Fig. **2a**).

### How are pathogens distributed across ontogeny?

To address the JCH assumption that adults are reservoirs of disease for juveniles, we explored pathogen distributions across ontogeny and forest strata, given ontogenetic development is associated with shifts in vertical position. Despite the understory juveniles being more intensively sampled, the observed and estimated richness and diversity values suggest that the pathogen community is slightly more diverse in adult canopy than understory leaves, driven by both undetected OTUs and slightly higher evenness in the canopy (Table **1**; Fig. **S7**). The pathogen communities of adults and juveniles exhibited modest, but significant, ontogenetic-specialization (Table **1**).

The dominant pathogens are largely shared between adult canopy and juvenile understory leaves and estimated community similarity is moderate to high (0.69–0.92) based on the abundance-based, Chao-adjusted Jaccard index, depending on the treatment of unique OTUs and imperfect detection of shared species. Thirty-seven of the 54 OTUs observed more than once, and all 14 of the OTUs observed 10 or more times, were found in adult canopy and juvenile understory leaves (Table **S4**; Fig. **2b**). The multiton OTUs tended to exhibit low stratum-specificity (average d′ = 0.05, max d′ = 0.17; Table **S5**). However, shared pathogens differ in their relative abundances and there is OTU turnover. Some OTUs were restricted to, or more abundant than expected by chance, in either the juvenile understory (e.g., *Calonectria*-A9) or adult canopy leaves (e.g., *Pestalotiopsis*-A16) (Table **S4**; Fig. **S2b**).

When we partitioned pathogen communities into specific host-by-ontogenetic stage combinations, estimated community similarity was significantly lower for between- than within-ontogenetic stage pairwise comparisons (mean = 66 versus 84%: Wilcoxon rank sum exact test: W = 6, *P* = 0.012; Fig. **S2b,c**). Concordantly, the pathogen communities of the two ontogenetic stages are compositionally distinct (PERMANOVA: F_1,12_ = 5.13, R^2^ = 0.237, *P* = 0.001; Fig. **S3b**), with no significant interaction between host and ontogenetic stage (F_2,12_ = 0.63, R^2^ = 0.058, *P* = 0.71). The communities had similar dispersion (average distance to median: adult canopy = 0.30, juvenile understory = 0.27; F_1,16_ = 0.193, *P* = 0.67). Including the 45 fungal isolates from understory trees in the category juvenile understory did not change conclusions about host- or ontogenetic-specificity. Twenty of the 24 OTUs observed from understory trees also occurred in seedlings or canopy trees (Fig. **S2d**); excluding understory tree isolates only increased the difference between juvenile understory and adult canopy pathogen communities.

### Are adult canopy leaves reservoirs of disease for understory con- or heterospecific juveniles?

Canopy leaves share phytopathogens with con- and heterospecific seedlings. Thirty-seven of the 40 multiton OTUs were isolated from the canopy leaves of an adult of one species and the understory leaves of a juvenile of another. For example, *Colletotrichum*-A1 infected canopy *A. excelsum* leaves and seedling leaves of *L. seemannii* and *C. elastica* (Fig. **S2a**). While estimated community similarity was greatest among leaves collected from the same stratum, canopy–understory comparisons also indicated substantial community sharing between adults and juveniles of both conspecifics and heterospecifics in the two strata (abundance-based, Chao-adjusted = 0.49–0.83; Fig. **S2b**).

### Does foliar disease severity vary between the canopy and understory?

Proportion of leaf area with disease was significantly lower in the canopy than at either understory height (mean±SD: canopy = 0.010±0.023, n = 80, >3m = 0.033±0.036, n = 80; <3m = 0.029±0.050, n = 78; understory >3m−canopy: difference in predicted proportion (Δ)±SE = 0.018±0.006, *z* = 3.14, *P* = 0.005; understory <3 m−canopy: Δ±SE = 0.011±0.005, *z* = 2.36, *P* = 0.048). Disease did not differ significantly between the two understory heights (Δ±SE = −0.007±0.007, *z* = −1.01, *P* = 0.57).

### Are temperature differences contributing to fungal turnover?

To explore the role of thermal performance and tolerance in fungal turnover across strata, we measured the relative growth rates and mortality of 53 isolates from adult canopy and juvenile understory leaves of *A. excelsum* at five temperatures, spanning the minimum ambient understory temperature to surface temperatures recorded for sun-exposed canopy leaves.

Temperature had a strong effect on growth (LMM: F₄_,727.36_ = 480.31, *P* < 0.001). Growth rate was generally highest at moderate temperatures (23–30°C), declining sharply at higher temperatures (Fig. **S5c**). Canopy- and understory-derived fungi did not differ in mean growth rate (LMM: F₁,_51.09_ = 0.023, *P* = 0.88) and there was no significant interaction between origin stratum and temperature, with canopy- and understory-derived fungi exhibiting similar thermal response patterns across temperatures (F₄,_727.36_ = 2.13, *P* = 0.08; Fig. **S5b,c**). Survival began to decline at 33.5°C (98.7%), dropped moderately to 81.1% at 37°C, and dramatically to 1.89% at 44°C. The single *Lasiodiplodia* sp. in our trials, isolated from an understory seedling, grew robustly at 37°C (black points and lines, Fig **S4d**) and survived incubation at 44°C, with all three replicates exhibiting radial growth after six days at room temperature. While temperature had a large effect on isolate survival (Bayesian GLMM Temperature: χ² = 56.72, df = 4, *P* < 0.001), stratum origin did not have a significant effect (Location: χ² = 3.13, df = 1, *P* = 0.08; Location × Temperature: χ² = 6.17, df = 4, *P* = 0.19). Baseline growth rates and temperature responses varied considerably among isolates (Fig. **S5a,b**). Although our experiments were not designed to evaluate taxonomic differences, taxonomy appeared to drive at least some of the observed variation (Fig **S4d**). The two most common genera, *Diaporthe* and *Colletotrichum*, exhibited distinct growth profiles across the temperatures (orange vs. gray points and lines, Fig. **S5d**).

## Discussion

### Foliar pathogen communities are diverse

Consistent with our first hypothesis, we isolated a diverse community of pathogens from symptomatic leaves of canopy trees and understory juveniles of the three focal tree species (Fisher’s α = 33.9). Foliar pathogen diversity was higher than in a temperate grassland surveyed using the same culturing and molecular methods (α = 16.4, 5 hosts, Spear & Mordecai, 2018), but lower than soilborne seed-infecting fungi in another lowland tropical forest in Panama (α = 80.8, 4 hosts, Sarmiento *et al*., 2017). The observed fungal genera include known phytopathogens (Davidson, 2000; Gilbert & Webb, 2007, Kluger et al., 2008; Schweizer *et al*. 2013; Spear & Broders, 2021; Spear *et al*., 2026). Because fungal genera often include diverse trophic strategies, we assayed pathogenicity. We confirmed pathogenicity for 68% of isolates tested. The prevalence of pathogenic isolates is likely higher because shadehouse conditions may not have replicated optimal infection conditions for all fungus–plant combinations (Bradley *et al*., 2003; Guyader *et al*., 2013). Additionally, some fungi may require more time to establish infections (Huang *et al*., 2018).

### Many foliar pathogens are multi-host

Our results suggest these foliar pathogens are multi-host, in agreement with our second hypothesis and studies of foliar, seed, and seedling phytopathogens and endophytes in Panama’s diverse lowland forests (Fig. **2a**; Augspurger & Wilkinson, 2007; Arnold & Lutzoni, 2007; Gilbert *et al*., 2007; Gilbert & Webb, 2007; Kluger *et al*., 2008; Higgins *et al*., 2011; Schweizer et al. 2013; Thomas *et al*., 2016; Sarmiento *et al*., 2017; Spear & Broders, 2021). Passively dispersed fungi may exhibit generalism in regions where host richness is high and individual hosts are rare or patchily distributed (May, 1991; Barrett *et al*., 2009; Newman & Derbyshire, 2020). Moreover, the co-evolutionary arms race between long-lived trees and fungi involves a mismatch between the generation times, population sizes, and modes of genetic exchange. Fungi with broad host ranges may evolve through interspecific gene flow, including horizontal gene transfer, genetic recombination, adaptive mutations, gene duplication and diversification, and regulatory evolution (Steenkamp *et al*., 2017). For necrotrophic and hemi-biotrophic pathogens, host-independent survival and reproduction may relax selection for adaptation to a specific host and facilitate persistence across unfavorable periods and exploitation of diverse substrates (Thomas *et al*., 2016).

Extensive pathogen sharing resulted in similar community compositions across the three hosts despite differences in physical and chemical defenses, leaf longevity and shedding, and local abundance (Tables **S1**, **S5**; Fig. **3a**). However, the pathogen community associated with *C. elastica* was more specialized than expected by chance, which could be driven by host-specific traits or its relatively high local abundance (Tables **1**, **S1**). Of the three hosts, *C. elastica* has the lowest leaf mass per area, highest total nitrogen per unit leaf dry mass, and shortest leaf lifespan, traits consistent with a resource-use strategy that prioritizes growth over defense investment and long-term persistence (Coley & Barone, 1996; Kitajima *et al*., 1997; García-Guzmán & Heil 2014). *C. elastica* are completely deciduous in the dry season, producing new leaves at the wet season onset (Kitajima *et al*., 1997). *C. elastica* also supported the richest and most diverse foliar pathogen community (Table **1**). Its short leaf lifespan and synchronous shedding may be an adaptive strategy to drop infected tissue, disrupt pathogen persistence in live foliage, and reduce pathogen load year to year (Table **S1**; Pipenbring *et al*., 2015). Synchronized deciduousness may also be diversity enhancing for the pathogen community because it interrupts fungal competition and restarts the community assembly process.

Theory and empirical evidence suggest coexisting plant species have different defense strategies that, along with pathogen host ranges, are phylogenetically conserved (Fine *et al*., 2006; Gilbert & Webb, 2007; but see Gilbert *et al*., 2007; Kursar *et al*., 2009; Spear & Broders, 2021). While our study was not designed to assess a phylogenetic signal in pathogen host range, the three tree species are in different orders, and all 40 multiton OTUs infected at least two tree species. This suggests host use is not strongly constrained by host phylogenetic relatedness in this system. Roy (2001) found geographic proximity better predicted pathogen–host associations than phylogenetic relatedness, while Gilbert *et al*. (2007) found fungi were more likely to be shared among abundant host species, regardless of host relatedness, suggesting opportunity plays an important role in host use patterns. Host defenses influence infection susceptibility and damage; therefore, differences in disease severity and survival could still reflect phylogenetic patterns in plant defense traits. Indeed, the three tree species differ in the proportion of canopy leaves with disease, with *L. seemannii* exhibiting the highest proportion, followed by *A. excelsum* and *C. elastica* (Gilbert, 1995).

Multi-host pathogens can influence forest diversity through interacting mechanisms, including differential host susceptibility, host affinity, and apparent competition. Multi-host pathogens can be effective specialists through host-specific disease severity or by exhibiting host affinity (disproportionate host use) (Gilbert, 2002; Barett *et al*., 2009; Benítez *et al*., 2013; Spear *et al*., 2015; Sarmiento *et al*., 2017; Spear & Broders, 2021; Spear & Mordecai 2024). While none of the observed OTUs exhibited host specialization, six exhibited host affinity (Table **S4**).

Host affinity may allow generalist pathogens to maximize fitness on preferred hosts, through adaptations that enhance infection and reproduction, while retaining the transmission and persistence opportunities of a broad host range. Furthermore, tree species differ in their tolerance of a shared pathogen, reflecting their ability to compensate for pathogen-induced damage, and maintain growth and reproduction (Strauss & Agrawal, 1999; Spear & Broders, 2021). A competent, disease-tolerant host can drive apparent competition by sustaining a multi-host pathogen that intensifies disease for another more susceptible host, indirectly suppressing its population growth (Rice & Westoby, 1982; Alexander & Holt, 1998). Empirical and theoretical work suggest multi-host pathogens can maintain host community diversity when a shared pathogen disproportionately harms the competitively dominant species (Gilbert, 2005; Viola *et al*., 2010).

### Adult canopy and juvenile understory leaves have distinct pathogen communities

Adult canopy and juvenile understory leaves shared numerically dominant foliar pathogens (**Figs. 1b, 2b**). Taxa present in both ontogenetic stages and strata may be environmentally tolerant species, possess highly effective dispersal modes, or benefit from the microclimate inside leaves. Fungi possess a variety of mechanisms to survive high temperatures, including latent cooling through evapotranspiration (Cordero *et al*., 2023). Host tissue may also aid thermoregulation, protect against desiccation and UV radiation, and facilitate dispersal.

Consistent with our third hypothesis, shared pathogens differed in relative abundance between adult canopy and juvenile understory leaves, and taxonomic turnover further distinguished their pathogen communities, resulting in significantly lower estimated similarity for leaves from different ontogenetic stages, regardless of host, than between leaves from different hosts of the same ontogenetic stage (**Figs. 3b, S6b,c**). In previous studies, fungal communities associated with leaves, decomposing wood, and soil also varied with forest strata (Gilbert, 1995; Gilbert *et al*., 2007; Scholtysik *et al*., 2013; Harrison *et al*., 2016; Gora *et al*., 2019; Looby *et al*., 2020). Compositional changes across ontogeny, and consequently strata, may reflect narrower abiotic tolerances, competitive ability, or dispersal constraints. Whereas the understory provides a buffered and relatively stable microclimate, potentially favoring pathogens with greater competitive abilities, canopy abiotic conditions are harsher, with pronounced daily fluctuations, which may favor pathogens with stress-tolerance traits (Lowman & Schowalter, 2012; De Frenne *et al*., 2021). Greater temporal variability in canopy abiotic conditions may also contribute to the higher evenness and diversity observed for the canopy pathogen community by reducing the likelihood of competitive exclusion. For some taxa, vertical dispersal may be constrained by spore traits, such as UV sensitivity, and the predominantly horizontal and downward movement of air and rain (Golan & Pringle, 2017). Seedlings are uniquely positioned to be inoculated with soilborne fungi by short-distance splash dispersal (Madden, 1997).

### Adult trees are reservoirs of disease for con- and heterospecific understory juveniles

Under the JCH, adults are thought to act as reservoirs of host-specific pathogens, disproportionately reducing the survival of nearby conspecific juveniles relative to heterospecific juveniles. We found that canopy leaves share fungal pathogens with both con- and heterospecific seedlings, contradicting that assumption (Figs. **1a**,**S2**). Because foliar pathogens are transmitted among heterospecific individuals, and understory juveniles possess a unique community, dispersal away from a conspecific adult does not influence a seedling’s pathogen community (Fig. **3b**). Soilborne, seed- and root-infecting pathogens also lack host specificity, suggesting host generalism maybe be the dominant pattern among tropical phytopathogens (Augspurger & Wilkinson, 2007; Sarmiento *et al*., 2017; Spear & Broders, 2021).

### Lower foliar disease severity in the canopy

We compared foliar disease between adult canopy and juvenile understory trees of *C. elastica* (excluding seedlings) to minimize differences in leaf size and age and better assess environmental effects on severity across strata. Pathogen damage was significantly lower in adult canopy leaves, consistent with our expectations and previous studies of disease and herbivory (Gilbert, 1995; Coley & Barone, 1996). Elevated disease severity in the understory may reflect stratum-specific leaf traits, host responses and fitness effects, and pathogen composition and activity. Disease development requires a susceptible host, virulent pathogen, and conducive environment (Agrios, 2005). Thicker canopy leaves with higher concentrations of secondary metabolites may be more disease resistant (Downum *et al*., 2001, Dominy *et al*., 2003). Moreover, only 1–2% of incoming solar energy reaches the understory, and light is an important regulator of plant defenses, with solar UV-B radiation enhancing resistance (Parker, 1995; Demkura & Ballaré, 2012; Ballaré, 2014).

Higher relative humidity, extended leaf wetness, and lower temperatures in the understory may enhance pathogen infection, reproduction, and dispersal. In an Australian rainforest, spores were 52-fold more abundant in the understory than the canopy (Gilbert & Reynolds, 2005). Higher spore abundance in the understory could reinforce a positive feedback loop, with repeated sporulation and infection amplifying local spore loads and disease development. Periodic high temperatures in the canopy may also reduce disease severity relative to the understory. In agricultural and natural systems, briefly exposing infected plants to high temperatures can reduce infection and symptom development, and model predictions indicate infection and disease development approach zero above 36°C (Guyader *et al*., 2013; Velásquez *et al*., 2018; Chen *et al*., 2024). Thus, the same pathogens may cause minimal symptoms in canopy leaves but trigger frequent and severe disease in understory leaves. Likewise, disease impacts are not uniform across ontogeny or environmental gradients, with greater damage to small, shaded seedlings than canopy trees due to their reduced photosynthetic capacity and limited carbon reserves. Slight leaf area reductions can reduce seedling survival, and foliar diseases frequently travel through petioles into shoots, causing seedling mortality (Clark & Clark, 1985; Fones *et al*., 2016; Haňáčková *et al*., 2017; Spear & Broders, 2021).

### Temperature is not a driver of pathogen turnover across strata

Because the understory averages 2–4°C cooler than the canopy (10–12°C at midday), and canopy leaf surfaces can reach 48°C, we hypothesized that canopy-derived fungi would have higher thermal tolerance and performance (Krause *et al*., 2010; Lowman & Schowalter, 2012). Contrary to expectations, thermal performance and tolerance were unrelated to isolate origin, suggesting temperature does not drive turnover across strata (Fig. **S4c**). Our experimental approach was a proxy for the warmer and drier conditions of the canopy, but the use of a single, constant temperature throughout each trial did not capture the forest’s cooler nighttime temperatures. Physiological recovery periods could influence cumulative thermal stress, growth, and survival, and alter the relative thermal performance of understory- and canopy-derived isolates. Additionally, our experiments focused on growth and survival *in vitro* and did not assess how temperature influences infection or disease development. Ultimately, disease outcomes reflect the combined thermal responses of both pathogen and host.

Most fungi are mesophilic, growing at 12–30°C (Robert *et al*., 2009). In our trials, growth generally peaked at 30°C and declined sharply at higher temperatures (Fig. **S5c**), consistent with a negative correlation between fungal thermal tolerance and geographic latitude, particularly at 30°C (Robert *et al*., 2015). A *Lasiodiplodia* sp. from an *A. excelsum* seedling, grew robustly at 37°C, and survived incubation at 44°C (Fig. **S5d**). *Lasiodiplodia* spp. are phytopathogens of numerous hosts in the tropics and subtropics and *L. theobromae* is economically important in Panamá as a pathogen of cashew, *A. occidentale* (Aguilera-Cogley *et al*., 2022; Jiang *et al*., 2025). *L. theobromae* is also an opportunistic human pathogen (Jiang *et al*., 2025). Thermotolerant phytopathogens may be emerging and underappreciated sources of human pathogens (Robert *et al*., 2009).

### Collective implications for JCH

Our results suggest leaves of canopy adults and understory juveniles share dominant pathogens but have compositionally distinct communities. The foliar pathogens are multi-host and overstory adults share disease with understory con- and heterospecific juveniles. While the composition of a juvenile’s pathogen community is not influenced by the identity of overstory adults, the impact of disease might be. Schweizer *et al*. (2013) found reduced seedling survival and growth and increased foliar damage under conspecific adults. To understand how pathogens contribute to tropical forest diversity, we must first understand fungal ecology and epidemiology, and plant–pathogen interactions across horizontal and vertical space, associated abiotic and biotic gradients, and life stages of long-lived trees.

## Acknowledgments

This project was supported by the Simons Foundation (429440). We are thankful to the authorities of Parque Natural Metropolitano and MiAmbiente (permit ARB-099-2021) for supporting this project. We also thank Kerrin Cha for field and lab assistance, and the STRI scientific coordinators and crane operators for logistical support. Finally, we acknowledge the granting agencies that have supported STRI’s Forest Global Earth Observatory (ForestGEO) and regular censuses of the PNM forest dynamics plot.

## Author contributions

ERS conceptualized the project, developed the methodology, performed statistical analyses, visualized the results, and wrote the manuscript. All authors conducted the research and contributed to manuscript revisions.

## Data availability

The datasets and R-scripts that support the findings of this study will be available in the Figshare repository.

