## Supporting Information for "How are phytopathogenic fungi distributed across hosts and ontogeny? Implications for their role in forest diversity maintenance"



Article acceptance date: Click here to enter a date.


The following Supporting Information is available for this article:

**Fig. S1** Map and images of the study site and tree species sampled.

**Fig. S2** Pathogen host and ontogenetic stage associations, richness, and sharing, and community similarity across ontogenetic stages versus hosts of the same ontogenetic stage.

**Fig. S3** Methods of shadehouse-based pathogenicity assays.

**Fig. S4** Quantification of total and pathogen-damaged leaf area.

**Fig. S5** Growth rates of fungi from canopy and understory leaves across five temperatures.

**Fig. S6** OTU accumulation and rank abundance curves for foliar pathogen community.

**Fig. S7** Rank-abundance curves for juvenile understory and adult canopy foliar pathogen communities.

**Table S1** Taxonomy, stem density, and tree and adult canopy leaf traits.

**Table S2** Light levels, air temperatures, and relative humidities of shadehouses used for pathogenicity assays versus ambient forest conditions.

**Table S3** Number of isolates, OTUs, and host and ontogenetic stage associations for each genus-level assignment**.**

**Table S4** Host- and ontogenetic stage-association metrics for each OTU.

**Table S5** Pairwise comparisons of pathogen richness and overlap for the three tree species.

**Methods S1** Methods for fungal estimated taxonomic placement and nomenclature.

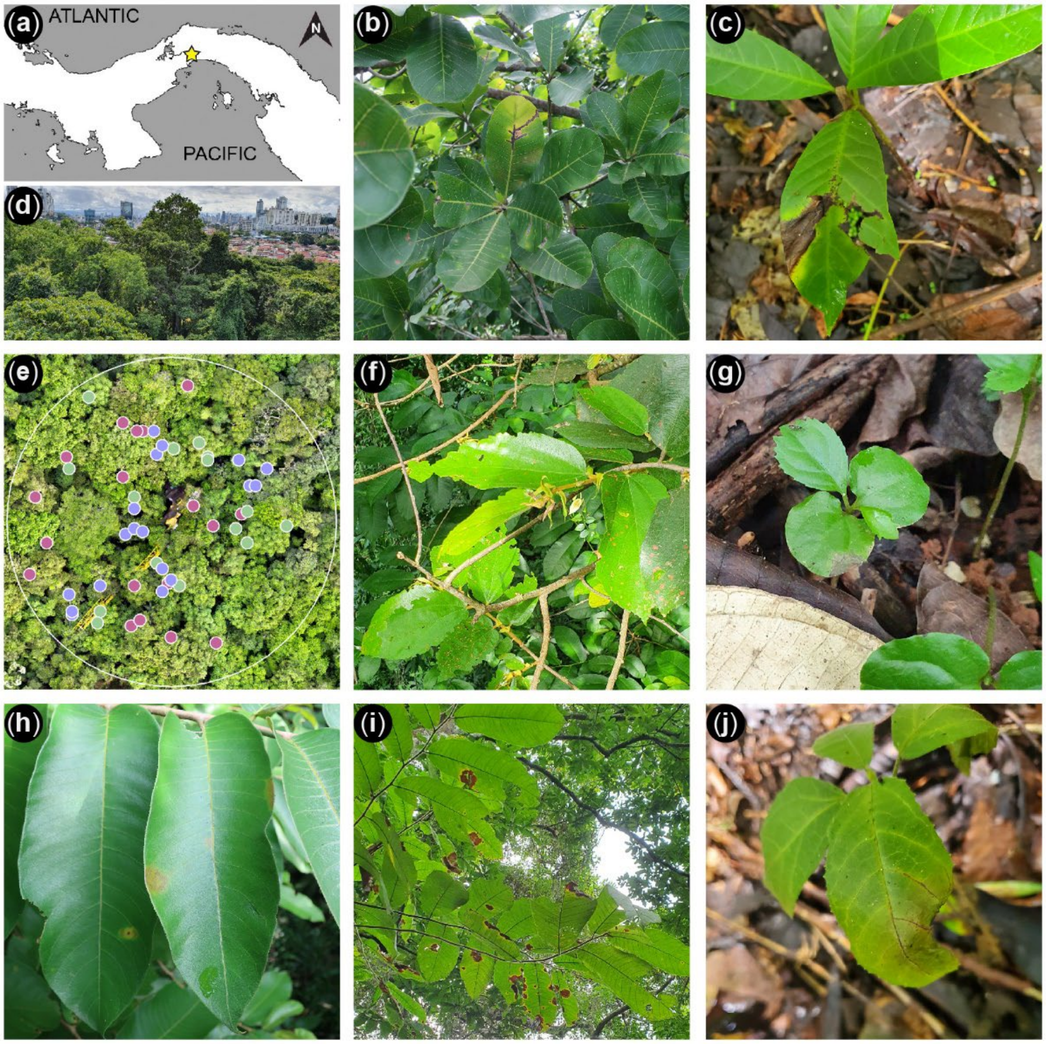


**Fig. S1** Map and images of the study site and tree species sampled. Parque Natural Metropolitano (8°59'39.9"N 79°32'34.8"W) is located at the northwestern edge of Panama City, Panama on the Pacific coast of the Isthmus (a, yellow star). Symptomatic leaves were collected from the canopy (d) and understory surrounding STRI’s canopy access crane (e). We focused on three tree species with more than five adult canopy trees accessible from the crane: *Anacardium excelsum* (b, c, pink points in e), *Luehea seemannii* (f, g, blue points in e), and *Castilla elastica* (h-j, green points in e). Juveniles and adults were opportunistically and haphazardly sampled around the crane on each sampling date. Canopy tree locations were GPS-georeferenced in 2022 to demonstrate relatively even spacing around the crane (e). Juvenile understory trees were only sampled in 2022 (i).

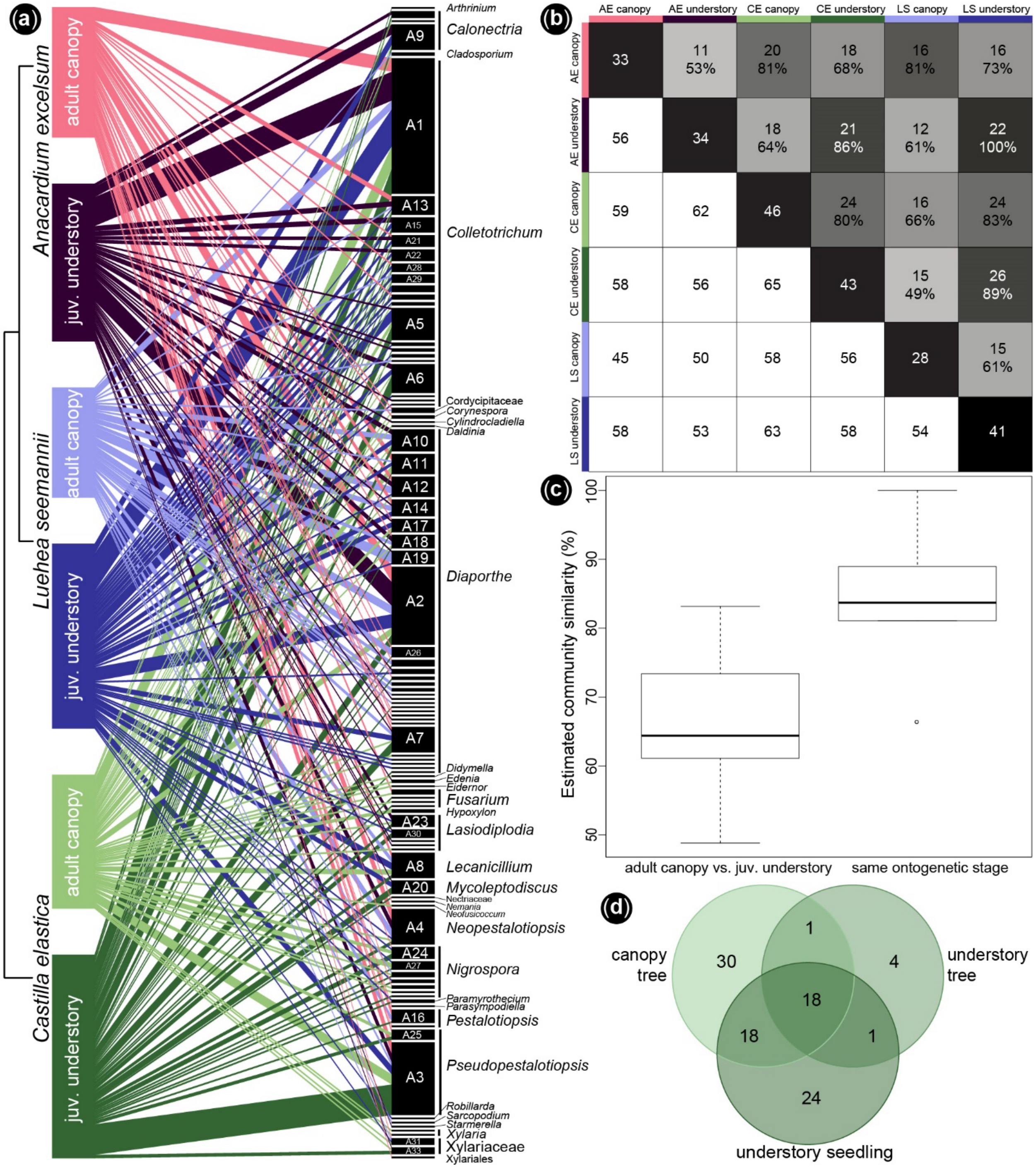


**Fig. S2** Bipartite plot depicting the observed host-by-ontogenetic stage associations of the 96 operational taxonomic units (OTUs) (a); matrix of pathogen richness and sharing across and between hosts and ontogenetic stages (b); boxplot contrasting the estimated community similarity for leaves from different ontogenetic stages (adult canopy vs. juvenile understory) against leaves from different hosts of the same ontogenetic stage (c); Venn diagrams depicting total and shared richness across leaves of canopy trees, and understory trees and seedlings (d). In the bipartite plot, host tree species (left) are arranged according to their phylogenetic relationship (a). For each host-by-ontogenetic stage combination, box heights are proportional to the number of unique isolates cultivated from symptomatic leaves. OTUs (right) are grouped by their estimated taxonomic placement, with box heights proportional to the number of isolates per OTU. OTUs observed ≥5 times are labeled with their unique alphanumeric code. The width of each connecting line is proportional to the number of times an OTU was isolated from a host–ontogenetic stage combination. In the matrix, observed OTU richness for each host–ontogenetic stage combination is listed in the diagonal black cells (b). The pooled number of OTUs for each pair is listed in the white cells (lower left of diagonal). Upper-right cells show the number of shared OTUs between each pair, followed by the estimated community compositional similarity based on the inverse of the abundance-based Chao-Jaccard dissimilarity index, which adjusts for unseen OTUs (0–100%, no shared OTUs to identical communities). Cell shading ranges from light to dark with increasing similarity. The estimated similarities account for observed shared OTUs and their relative abundances, as well as the potential underestimation of similarity due to rare or undetected OTUs. As depicted in the boxplot, estimated pathogen community similarity was significantly lower for between- host–ontogenetic stage pairwise comparisons (mean = 66%) than for within- host–ontogenetic stage pairwise comparisons (mean = 0.84) (Wilcoxon rank sum exact test: $W = 6$, $P = 0.012$) (c). In the Venn diagram, the numbers in each circle sum to the observed OTU richness of that life stage for *C. elastica* in 2022 (d). Numbers in overlapping areas depict observed shared richness.

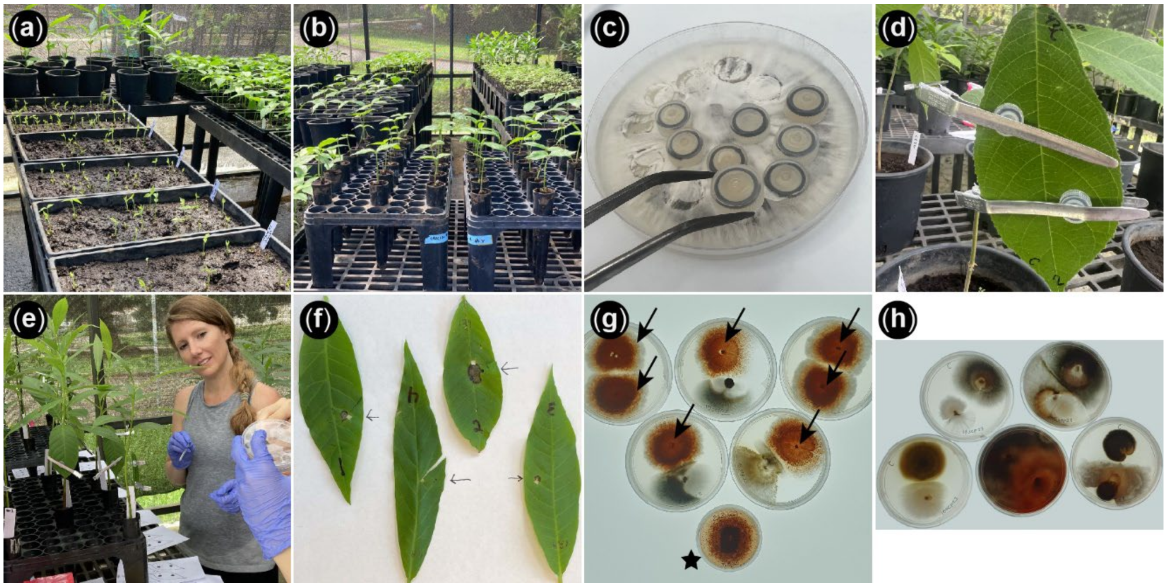


**Fig. S3** . Methods used to assay the pathogenicity of fungi isolated from symptomatic leaves of *A. excelsum*, *L. seemannii*, and *C. elastica*. Each isolate was inoculated onto the leaves of the host species from which it was derived. Seedlings were grown from seeds collected in PNM, surface-sterilized (sequential washes of 95% EtOH (10 s), 10% commercial bleach (2 min), 70% EtOH (2 min), and germinated in seed trays in commercial soil in screened-in shade houses in Gamboa, Panama (a). Prior to inoculation, seedlings were transplanted into individual pots (b). We secured polypyrene caps (USA Scientific: 10/13 mm inner/outer diam., vol. 0.35ml) filled with Malt Extract Agar amended with 0.02% (w/v) chloramphenicol antibiotic (MEA+C) that were either colonized by a single isolate or uncolonized (controls) to the adaxial (top) surface of healthy, mature leaves using Goody aluminum sectioning clips (d, e; modified from Gilbert & Webb, 2007). For each treatment, 10 replicates were randomly distributed across 10 unique plants. Leaves were pre-labeled with the assigned treatments using a permanent marker (d, f). To generate colonized caps, agar-filled caps were aseptically placed agar-side-down on an actively and axenically growing isolate in a 100-mm diameter MEA+C plate (c). The number of treatment caps per leaf (1–2) varied across tree species due to differences in the arrangement, morphology, and size of seedling leaves. For leaves receiving two distinct treatments, the inoculation sites were vertically (petiole to tip) staggered and positioned on opposite sides of the central vein (d). Individual plants received multiple treatments, with the total number per plant depending on plant size and the availability of mature, healthy, and well-spaced leaves. Author E. R. Spear applying treatments to seedlings (e). Seven days post inoculation, we harvested all experimental leaves. Damage was not quantified or compared between treatments because it was generally minimal (f). To evaluate an isolate’s infectivity, tissue was excised from the advancing margin of disease or, when no disease was visible, the point where the cap was attached, surface sterilized, and plated on MEA+C for all harvested leaves. Hyphae emerging from inoculated (g) and paired control (h) leaf pieces were compared morphologically (color, texture, form, elevation, etc.) to the original inoculum (black star, g). We considered hyphae morphologically identical to the isolate inoculated onto the leaves to be successful infections (black arrows, g). For example, a *Calonectria* isolate (black star, g) infected seven of the 10 *A. excelsum* leaves it was inoculated onto (black arrows, g). Leaf tissue treated with the inoculum-free, agar-filled control caps was naturally colonized by diverse fungi and consistently yielded a highly variable assortment of morphologies (h).

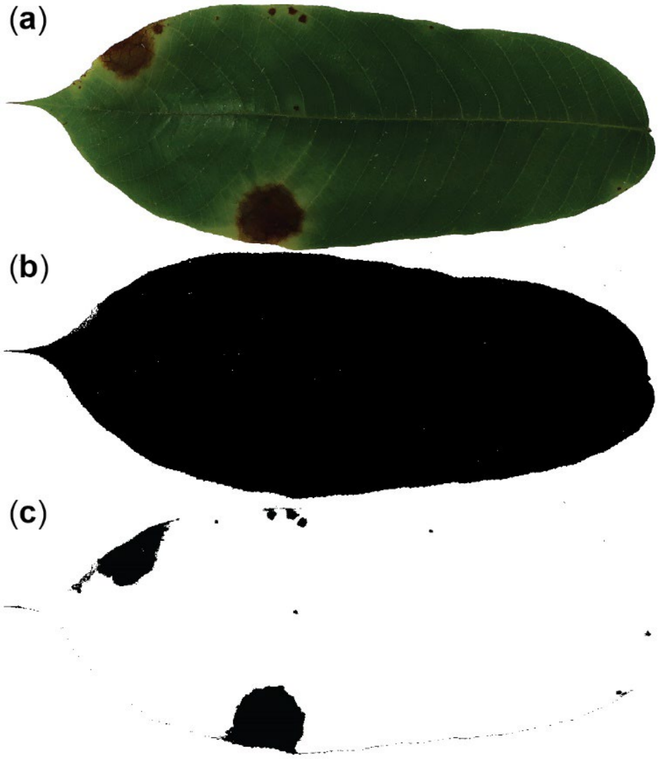


**Fig. S4** Total leaf area and area with disease were quantified from digital images using ImageJ (Schneider *et al*., 2012; Pride *et al*., 2020). Leaves were photographed against a white background (a). Total leaf and diseased area were measured by converting color images into binary masks, with area recorded in pixels (b, c). Disease severity was calculated as the proportion of diseased pixels relative to total leaf area.

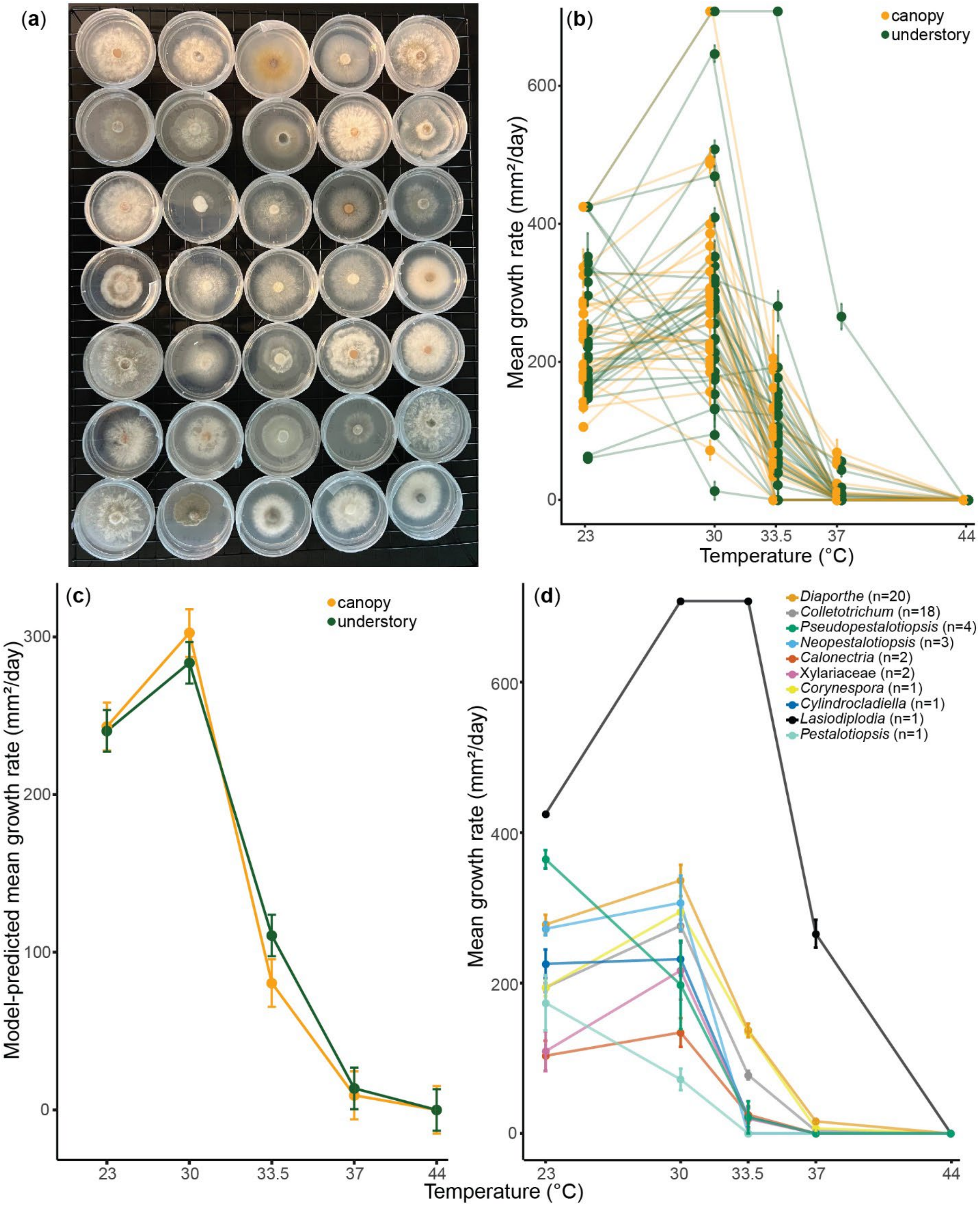



**Fig. S5** Differential growth of fungi incubated at 23°C (a) and growth rates ($mm^2$/day) of isolates from adult canopy and juvenile understory leaves of *Anacardium excelsum* across five temperatures (23–44°C; b–d). Using a Max Q6000 incubated chamber (Thermo Scientific, Waltham, MA, USA), we tested the thermal tolerance and performance of 53 isolates from adult canopy (orange) and juvenile understory (green) leaves (b). Points are mean growth rates (±1 SE) for each isolate. For each replicate (3 per isolate per temperature), an agar plug (7 mm diam.) was aseptically excised from the original axenic culture and placed in the center of an individual petri dish of MEA+C (a, Kord-Valmark™ 2901 Sterile Petri Dish, Stackable Mono Plate, Polystyrene, OD x H: 60 x 15mm). Points represent model-predicted estimated marginal means (±1 SE) of growth rate from a linear mixed-effects model including temperature, stratum, and their interaction, with isolate included as a random intercept (c). Growth rates declined sharply above 30°C (b–d). Canopy- and understory-derived isolates exhibit similar thermal response patterns across the temperatures (b,c). Mean growth rate (± SE) of isolates across temperatures, grouped by genus (d). Legend labels specify the number of unique isolates tested per genus. Thirty isolates could only be identified to family (Xylariaceae). For genera represented by a single isolate, the mean growth rate (± SE) was calculated from the three replicates per trial. The two most commonly observed genera, and consequently best represented, *Diaporthe* (orange) and *Colletotrichum* (gray) exhibited notably different temperature responses.

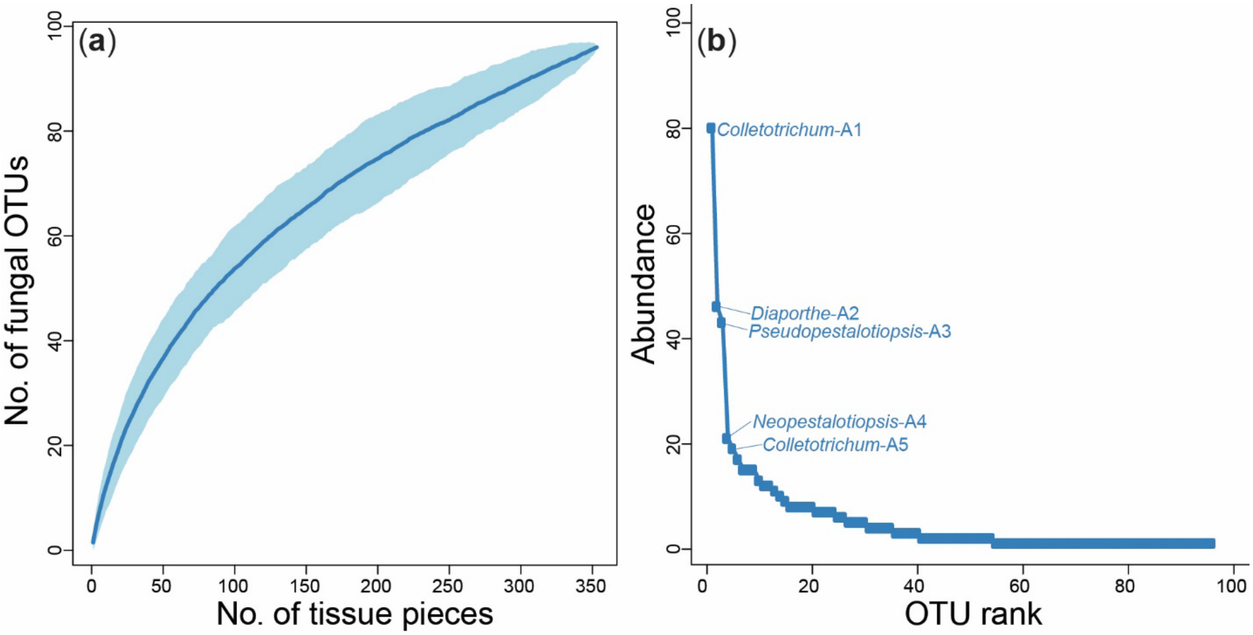


**Fig. S6** Operational taxonomic unit (OTU) accumulation curve for pathogens isolated from symptomatic leaves of three tree species in Parque Natural Metropolitano, Panamá (a), and rank-abundance curve showing the number of isolates per OTU, ranked from most to least abundant (b). OTUs are clustered based on 99% sequence similarity. The non-asymptotic curve shows mean OTU accumulation across 100 randomizations of tissue-piece sampling order, indicating the sampling was incomplete and that pathogen diversity was high (a). For the rank-abundance curve, the five most abundant OTUs are labeled by their estimated genus-level taxonomy and alphanumeric code (b).

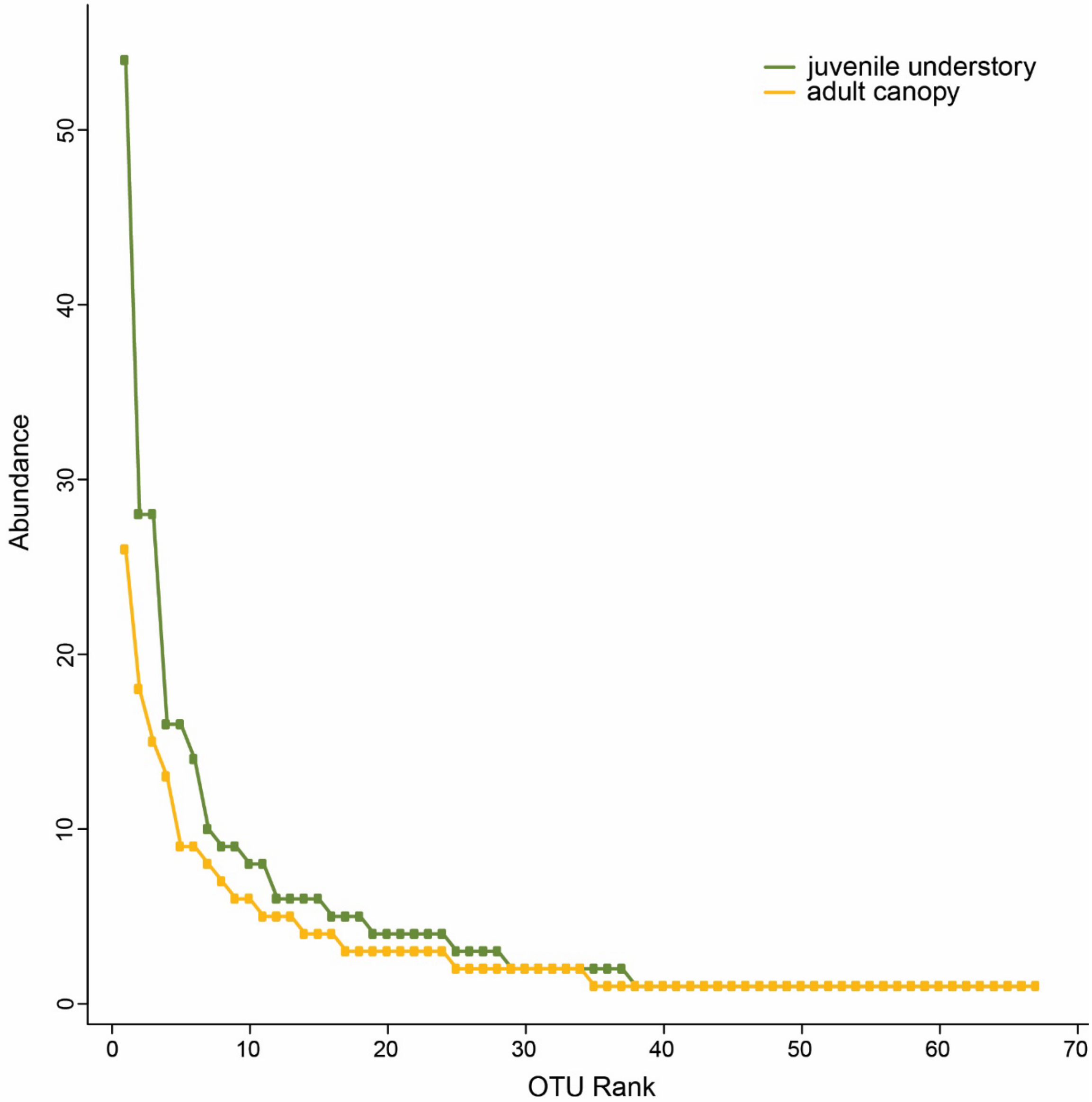


**Fig. S7** Rank-abundance curves, showing the number of isolates per OTU ranked from most to least abundant, for juvenile understory and adult canopy foliar pathogen communities.

**Table S1** Fungi were isolated from symptomatic leaves of three tree species. For each tree species, the following is listed: taxonomy, number of individuals with a trunk diameter at breast height (DBH) ≥1 cm (as of 2023) in the 1-ha forest dynamics plot situated under the Parque Natural Metropolitano crane and tree and adult canopy leaf traits.

| | | | **Tree traits** | | **Leaf traits** | | |
|---|---|---|---|---|---|---|---|
| **Tree species** | **Family<br>Order** | **Abundance in plot[1]<br>(DBH range)** | **Height at maturity (m)[2]** | **Successional status[2,3]** | **Phenology†** | **Peak prod. of new leaves[2]** | **Mean (±SD) longevity (days)[2]** |
| *Anacardium excelsum* | Anacardiaceae<br>Sapindales | 1<br>(1-10 cm)<br>32<br>(11-142 cm) | 20–40 | early-late | semi-deciduous | Dec.–Jan. | 257±133 |
| *Castilla elastica* | Moraceae<br>Rosales | 52<br>(1-10 cm)<br>90<br>(11-75 cm) | 10–30 | early | deciduous | Apr.–May | 177±61 |
| *Luehea seemannii* | Malvaceae<br>Malvales | 1<br>(1-10 cm)<br>23<br>(11-64 cm) | 15–30 | early-late | semi-deciduous | Jun.–Jul.<br>Oct-Dec. | 193±94 |

[1] **ForestGEO. 2024.** ForestGEO Data Portal. [WWW document] URL https://ctfs.si.edu/datarequest/. [accessed 9 September 2024].

[2] **Kitajima K, Mulkey SS, Wright SJ. 1997.** Seasonal leaf phenotypes in the canopy of a tropical dry forest: photosynthetic characteristics and associated traits. *Oecologia* **109**: 490–498.

[3] **Mayoral C, van Breugel M, Cerezo A, Hall JS. 2017.** Survival and growth of five Neotropical timber species in monocultures and mixtures. *Forest Ecology and Management* **403**: 1–11.

**Table S2** Light levels, air temperatures, and relative humidities of the two screened shadehouses in Gamboa, Panama (9°7'9.87"N, 79°42'4.96"W) used to raise seedlings and conduct pathogenicity assays (Fig. S2a,b,e) versus the forest understory and canopy near the Smithsonian Tropical Research Institute (STRI) canopy access crane in PNM, Panama (8°59'39.9"N, 79°32'34.8"W). The shadehouses were covered on all sides with shade cloth, and their roofs were covered with plastic to minimize external contamination and to mimic the forest understory. Photosynthetically active radiation (PAR, in µmol of photons/s/m2) was measured inside and directly outside the shadehouses at 5-minute intervals with a LI-190 quantum sensor (LI-COR, Lincoln, NE, USA) and Campbell CR-1000X datalogger (Campbell Scientific, Logan, UT, USA). Shadehouse light levels are slightly higher than percent transmittance measured in the understory of a similarly aged seasonally dry forest near PNM (2.1±0.9%; Brenes-Arguedas et al., 2011). In 2006, Brenes-Arguedas et al. (2011) measured instantaneous light 0.5 m above the floor of the forest on Gunn Hill in Ciudad del Saber, Panama (9°0'N, 79°35'W) with LI-190 quantum sensors (LI-COR), and QSO sensors (Apogee Instruments, Logan, UT, USA) and CR200 and CR1000 data-loggers (Campbell Scientific, Inc., Logan, UT, USA). Both shadehouses were used to grow seedlings, but only shadehouse 1 was used for inoculation experiments. In 2024, we simultaneously measured air temperature and relative humidity in both shadehouses. Measurements were taken at a one-minute interval with HOBO Temperature/RH Data Loggers - MX2301A (Onset, Bourne, MA, USA). We obtained air temperature and relative humidity data for the same date ranges in 2024 from STRI’s Physical Monitoring Program. At PNM, air temperature and relative humidity data were measured above the canopy (65 m aboveground) at 15-min intervals with a CS215 Temperature and Relative Humidity Probe (Campbell Scientific) (Paton 2022a, 2022b).

| Location<br>Measurement dates | Mean ± SD % PAR | Mean ± SD air temperature. (°C) | Mean ± SD relative humidity (%) |
| --- | --- | --- | --- |
| Shadehouse 1 | | | |
| October 12-19, 2022 | 5.52±0.39 | | |
| Jan. 10–17, 2024 | | 28.04±4.31 | 78.91±14.62 |
| Apr. 19–May 9 | | 28.42±3.91 | 80.61±14.28 |
| Shadehouse 2 | | | |
| October 12-19, 2022 | 5.52±0.30 | | |
| Jan. 10–17, 2024 | | 27.67±3.72 | 79.67±13.26 |
| Apr. 19–May 9, 2024 | | 28.54±4.06 | 80.47±14.63 |
| PNM above canopy | | 27.15±2.27 | 84.71±8.72 |

| | | |
|---|---|---|
| Jan. 10–17, 2024<br>Apr. 19–May 9, 2024 | 27.07±1.99 | 83.60±10.47 |

**Table S3** Number of isolates, OTUs, and host and ontogenetic stage associations for each genus-level assignment. Nearly all isolates are in the phylum Ascomycota; only Eidernor belongs to Basidiomycota. For each genus, we report the number of unique OTUs and isolates observed, and the hosts (AE = Anacardium excelsum, CE = Castilla elastica, LS = Luehea seemannii) and ontogenetic stages (C = adult canopy, U = juvenile understory) from which isolates were recovered. Taxa with an asterisk include at least one isolate with confirmed pathogenicity. Pathogenicity was assayed for 215 of the 543 isolates.

| Class | Order | Family | Genus | Num. of isolates | Num. of OTUs | Host(s) | Ontogenetic stage(s) |
|---|---|---|---|---|---|---|---|
| Sordariomycetes | Amphisphaeriales | Apiosporaceae | *Arthrinium** | 1 | 1 | CE | U |
| | | | *Nigrospora** | 21 | 7 | AE,CE,LS | C,U |
| | | Sporocadaceae | *Neopestalotiopsis** | 21 | 1 | AE,CE,LS | C,U |
| | | | *Pestalotiopsis** | 9 | 2 | AE,CE,LS | C,U |
| | | | *Pseudopestalotiopsis** | 49 | 2 | AE,CE,LS | C,U |
| | | | *Robillarda* | 1 | 1 | LS | U |
| | Diaporthales | Diaporthaceae | *Diaporthe** | 164 | 28 | AE,CE,LS | C,U |
| | Glomerellales | Glomerellaceae | *Colletotrichum** | 179 | 19 | AE,CE,LS | C,U |
| | Hypocreales | Cordycipitaceae | undetermined | 3 | 1 | AE,CE,LS | C |
| | | | *Lecanicillium* | 15 | 1 | AE,CE,LS | C,U |
| | | Nectriaceae | *Calonectria** | 20 | 3 | AE,CE,LS | C,U |
| | | | *Cylindrocladiella** | 1 | 1 | AE | U |
| | | | *Fusarium** | 6 | 4 | AE,CE | C,U |
| | | | undetermined* | 1 | 1 | CE | U |
| | | | *Sarcopodium* | 1 | 1 | LS | C |
| | | Stachybotryaceae | *Paramyrothecium** | 2 | 1 | CE,LS | U |
| | Parasympodiellales | Parasympodiellaceae | *Parasympodiella* | 1 | 1 | AE | C |
| | Xylariales | Hypoxylaceae | *Daldinia* | 1 | 1 | CE | C |
| | | | *Hypoxylon* | 2 | 1 | CE | C |
| | | undetermined | undetermined | 1 | 1 | AE | C |
| | | Xylariaceae | *Nemania* | 1 | 1 | AE | C |
| | | | *Xylaria** | 2 | 2 | CE | C |
| | | | undetermined* | 8 | 2 | AE,CE,LS | C,U |
| Dothideomycetes | Botryosphaeriales | Botryosphaeriaceae | *Lasiodiplodia** | 15 | 5 | AE,CE,LS | C,U |

| | | | | | | | |
|---|---|---|---|---|---|---|---|
| | | | *Neofusicoccum* | 1 | 1 | CE | C |
| | Cladosporiales | Cladosporiaceae | *Cladosporium* | 2 | 1 | CE,LS | C |
| | Muyocopronales | Muyocopronaceae | *Mycoleptodiscus* | 8 | 1 | AE,CE,LS | U |
| | Pleosporales | Corynesporascaceae | *Corynespora* | 2 | 1 | AE,CE | C |
| | | Didymellaceae | *Didymella* | 1 | 1 | CE | C |
| | | Phaeosphaeriaceae | *Edenia* | 2 | 1 | AE,CE | C,U |
| Exobasidiomycetes | Exobasidiales | *incertae sedis* | *Eidernor* | 1 | 1 | CE | C |
| Saccharomycetes | Saccharomycetales | Trichomonascaceae | *Starmerella* | 1 | 1 | AE | U |

**Table S4** Host- and ontogenetic stage-association metrics for the fungal OTUs isolated from symptomatic leaves of A. excelsum, C. elastica, and L. seemannii collected from juveniles in the understory and adults in the canopy of PNM. OTUs are listed in order of abundance. For each OTU, the following is listed: lowest estimated taxonomic assignment, number of isolates and the proportion of total isolates, followed by specialization metrics calculated separately for host and ontogenetic stage associations. For each association type, we report the number of observed interactions, d′ (standardized specialization index), the mean and standard deviation (SD) of d′ values generated from null model simulations, the standardized effect size (SES) of the observed d′ relative to the null distribution, the probability of obtaining the observed or more extreme value under the null model (unadjusted P and the Benjamini–Hochberg adjusted P-value controlling for multiple comparisons, PBHadj). The specialization index d' quantifies the extent to which an OTU associates with particular host or ontogenetic stage relative to random associations (Dormann 2011), with values ranging from 0 (perfect generalist) to 1 (perfect specialist). Positive and negative SES values indicate greater and lower specialization than expected under the null model, respectively, and larger absolute SES values indicate stronger departures from randomness. SES values greater than two and P-values ≤0.05 (bold font) indicate a significant deviation from expectations for random associations. Specialization metrics are included for all OTUs; however, they cannot be reliably estimated for rare OTUs and should be interpreted with caution.

| | | | **Host-associations** | | | | | | | **Ontogenetic stage -associations** | | | | | | |
|---|---|---|---|---|---|---|---|---|---|---|---|---|---|---|---|---|
| **Est. taxonomic assignment-OTU** | **Num. of isolates** | **Prop. of isolates** | **Num. obs.** | **d'** | **Null mean d'** | **Null d' SD** | **SES** | ***P*** | $\boldsymbol{P}_{\mathbf{BHadj}}$ | **Num. obs.** | **d'** | **Null mean d'** | **Null d' SD** | **SES** | ***P*** | $\boldsymbol{P}_{\mathbf{BHadj}}$ |
| *Colletotrichum*-A1 | 80 | 0.147 | 3 | 0 | 0.01 | 0.01 | -0.9 | 0.14 | 1 | 2 | 0.01 | 0 | 0 | 1.13 | 0.25 | 1 |
| *Diaporthe*-A2 | 46 | 0.085 | 3 | 0.03 | 0.01 | 0.01 | 3.27 | **0.026** | 0.80 | 2 | 0 | 0 | 0 | -0.7 | 0.49 | 1 |
| *Pseudopestalotiopsis*-A3 | 43 | 0.079 | 3 | 0.04 | 0.01 | 0.01 | 3.43 | **0.026** | 0.80 | 2 | 0 | 0 | 0 | -0.2 | 0.81 | 1 |
| *Neopestalotiopsis*-A4 | 21 | 0.039 | 3 | 0.05 | 0.01 | 0.01 | 2.8 | **0.040** | 0.80 | 2 | 0.03 | 0.01 | 0 | 2.19 | 0.13 | 1 |
| *Colletotrichum*-A5 | 19 | 0.035 | 3 | 0.07 | 0.02 | 0.02 | 3.05 | **0.042** | 0.80 | 2 | 0.04 | 0.01 | 0 | 3.03 | 0.07 | 1 |
| *Colletotrichum*-A6 | 17 | 0.031 | 3 | 0.05 | 0.02 | 0.02 | 1.68 | 0.14 | 1 | 2 | 0.09 | 0.01 | 0 | 7.04 | **0.006** | **0.58** |
| *Diaporthe*-A7 | 15 | 0.028 | 3 | 0.01 | 0.02 | 0.02 | -0.5 | 0.87 | 1 | 2 | 0 | 0.01 | 0 | -0.4 | 1 | 1 |
| *Lecanicillium*-A8 | 15 | 0.028 | 3 | 0.01 | 0.02 | 0.02 | -0.2 | 0.94 | 1 | 2 | 0.02 | 0.01 | 0 | 0.92 | 0.35 | 1 |

| | | | | | | | | | | | | | | | | |
|---|---|---|---|---|---|---|---|---|---|---|---|---|---|---|---|---|
| *Calonectria*-A9 | 15 | 0.028 | 3 | 0.02 | 0.02 | 0.02 | -0.1 | 0.78 | 1 | 2 | 0.08 | 0.01 | 0 | 5.4 | **0.014** | **0.62** |
| *Diaporthe*-A10 | 13 | 0.024 | 3 | 0.01 | 0.02 | 0.02 | -0.4 | 0.90 | 1 | 2 | 0.01 | 0.01 | 0 | -0.4 | 1 | 1 |
| *Diaporthe*-A11 | 12 | 0.022 | 3 | 0 | 0.02 | 0.02 | -0.9 | 0.31 | 1 | 2 | 0.06 | 0.01 | 0 | 3.03 | 0.08 | 1 |
| *Diaporthe*-A12 | 12 | 0.022 | 3 | 0.06 | 0.02 | 0.02 | 1.54 | 0.16 | 1 | 2 | 0.04 | 0.01 | 0 | 1.77 | 0.15 | 1 |
| *Colletotrichum*-A13 | 11 | 0.02 | 3 | 0.03 | 0.02 | 0.03 | 0.18 | 0.65 | 1 | 2 | 0 | 0.01 | 0 | -0.6 | 0.88 | 1 |
| *Diaporthe*-A14 | 10 | 0.018 | 2 | 0.12 | 0.03 | 0.03 | 3.18 | **0.050** | 0.80 | 2 | 0.02 | 0.01 | 0 | 0.28 | 0.67 | 1 |
| *Colletotrichum*-A15 | 9 | 0.017 | 3 | 0 | 0.03 | 0.03 | -0.9 | 0.19 | 1 | 1 | 0.13 | 0.01 | 0 | 5.73 | **0.020** | **0.62** |
| *Pestalotiopsis*-A16 | 8 | 0.015 | 3 | 0.04 | 0.03 | 0.03 | 0.15 | 0.59 | 1 | 2 | 0.11 | **0.01** | **0** | **4.35** | **0.050** | **0.96** |
| *Diaporthe*-A17 | 8 | 0.015 | 3 | 0 | 0.03 | 0.04 | -0.9 | 0.17 | 1 | 2 | 0 | 0.02 | 0 | -0.7 | 0.55 | 1 |
| *Diaporthe*-A18 | 8 | 0.015 | 3 | 0.02 | 0.03 | 0.03 | -0.4 | 0.90 | 1 | 2 | 0 | 0.02 | 0 | -0.6 | 0.96 | 1 |
| *Diaporthe*-A19 | 8 | 0.015 | 2 | 0.18 | 0.03 | 0.03 | 4.43 | **0.004** | 0.38 | 2 | 0.06 | 0.01 | 0 | 1.94 | 0.13 | 1 |
| *Mycoleptodiscus*-A20 | 8 | 0.015 | 3 | 0.02 | 0.03 | 0.03 | -0.3 | 0.99 | 1 | 1 | 0.12 | **0.02** | **0** | **4.89** | **0.026** | **0.62** |
| *Colletotrichum*-A21 | 7 | 0.013 | 3 | 0.01 | 0.04 | 0.04 | -0.8 | 0.61 | 1 | 2 | 0.01 | 0.02 | 0 | -0.4 | 1 | 1 |
| *Colletotrichum*-A22 | 7 | 0.013 | 3 | 0 | 0.04 | 0.04 | -1 | 0.20 | 1 | 2 | 0.04 | 0.02 | 0 | 0.75 | 0.55 | 1 |
| *Lasiodiplodia*-A23 | 7 | 0.013 | 3 | 0.02 | 0.04 | 0.04 | -0.5 | 0.87 | 1 | 2 | 0.04 | 0.02 | 0 | 0.82 | 0.52 | 1 |
| *Nigrospora*-A24 | 7 | 0.013 | 3 | 0.06 | 0.04 | 0.04 | 0.56 | 0.45 | 1 | 2 | 0 | 0.02 | 0 | -0.7 | 0.63 | 1 |
| *Pseudopestalotiopsis*-A25 | 6 | 0.011 | 2 | 0.09 | 0.04 | 0.04 | 1.23 | 0.33 | 1 | 2 | 0.03 | 0.02 | 0 | 0.25 | 0.46 | 1 |
| *Diaporthe*-A26 | 6 | 0.011 | 3 | 0.06 | 0.04 | 0.04 | 0.31 | 0.65 | 1 | 2 | 0.08 | 0.02 | 0 | 1.99 | 0.21 | 1 |
| *Nigrospora*-A27 | 5 | 0.009 | 2 | 0.11 | 0.04 | 0.05 | 1.39 | 0.22 | 1 | 2 | 0.02 | 0.02 | 0 | -0.2 | 1 | 1 |
| *Colletotrichum*-A28 | 5 | 0.009 | 3 | 0 | 0.04 | 0.05 | -1 | 0.30 | 1 | 2 | 0 | 0.02 | 0 | -0.7 | 0.69 | 1 |
| *Colletotrichum*-A29 | 5 | 0.009 | 2 | 0.08 | 0.05 | 0.05 | 0.74 | 0.57 | 1 | 2 | 0 | 0.02 | 0 | -0.7 | 0.69 | 1 |
| *Lasiodiplodia*-A30 | 5 | 0.009 | 3 | 0.02 | 0.04 | 0.05 | -0.6 | 0.96 | 1 | 1 | 0.11 | 0.02 | 0 | 2.66 | 0.15 | 1 |
| Xylariaceae-A31 | 4 | 0.007 | 3 | 0.01 | 0.05 | 0.05 | -0.9 | 0.65 | 1 | 2 | 0.05 | 0.03 | 0 | 0.5 | 0.57 | 1 |
| *Diaporthe*-A32 | 4 | 0.007 | 3 | 0.01 | 0.06 | 0.05 | -1 | 0.61 | 1 | 2 | 0.05 | 0.03 | 0 | 0.48 | 0.59 | 1 |
| Xylariaceae-A33 | 4 | 0.007 | 2 | 0.09 | 0.06 | 0.05 | 0.59 | 0.54 | 1 | 2 | 0.01 | 0.03 | 0 | -0.5 | 1 | 1 |
| *Calonectria*-A34 | 4 | 0.007 | 2 | 0.07 | 0.06 | 0.05 | 0.23 | 1 | 1 | 1 | 0.10 | 0.03 | 0 | 1.73 | 0.30 | 1 |
| *Colletotrichum*-A35 | 4 | 0.007 | 2 | 0.10 | 0.06 | 0.05 | 0.86 | 0.43 | 1 | 1 | 0.10 | 0.03 | 0 | 1.73 | 0.32 | 1 |
| *Nigrospora*-A36 | 3 | 0.006 | 2 | 0.08 | 0.08 | 0.06 | -0 | 0.72 | 1 | 2 | 0.02 | 0.04 | 0.1 | -0.3 | 1 | 1 |
| *Colletotrichum*-A37 | 3 | 0.006 | 2 | 0.10 | 0.08 | 0.05 | 0.32 | 0.57 | 1 | 2 | 0 | 0.03 | 0.1 | -0.7 | 0.89 | 1 |
| *Diaporthe*-A38 | 3 | 0.006 | 2 | 0.10 | 0.08 | 0.06 | 0.28 | 0.60 | 1 | 2 | 0 | 0.04 | 0.1 | -0.8 | 0.88 | 1 |
| *Fusarium*-A39 | 3 | 0.006 | 2 | 0.09 | 0.08 | 0.06 | 0.13 | 0.80 | 1 | 1 | 0.17 | 0.04 | 0.1 | 2.53 | 0.14 | 1 |

| | | | | | | | | | | | | | | | | |
|---|---|---|---|---|---|---|---|---|---|---|---|---|---|---|---|---|
| Cordycipitaceae-A40 | 3 | 0.006 | 3 | 0 | 0.08 | 0.06 | -1.4 | 0.44 | 1 | 1 | 0.17 | 0.04 | 0.1 | 2.55 | 0.14 | 1 |
| *Nigrospora*-A41 | 2 | 0.004 | 2 | 0 | 0.05 | 0.06 | -0.8 | 0.47 | 1 | 1 | 0.09 | 0.06 | 0.1 | 0.54 | 1 | 1 |
| *Corynespora*-A42 | 2 | 0.004 | 2 | 0 | 0.05 | 0.06 | -0.7 | 0.99 | 1 | 1 | 0.16 | 0.06 | 0.1 | 1.7 | 0.31 | 1 |
| *Nigrospora*-A43 | 2 | 0.004 | 2 | 0 | 0.05 | 0.06 | -0.7 | 0.98 | 1 | 1 | 0.16 | 0.06 | 0.1 | 1.69 | 0.32 | 1 |
| *Diaporthe*-A44 | 2 | 0.004 | 2 | 0 | 0.05 | 0.06 | -0.7 | 0.94 | 1 | 2 | 0 | 0.06 | 0.1 | -1 | 0.95 | 1 |
| *Colletotrichum*-A45 | 2 | 0.004 | 2 | 0 | 0.05 | 0.06 | -0.8 | 0.44 | 1 | 2 | 0 | 0.06 | 0.1 | -1 | 0.95 | 1 |
| *Edenia*-A46 | 2 | 0.004 | 2 | 0 | 0.05 | 0.06 | -0.7 | 0.93 | 1 | 2 | 0 | 0.06 | 0.1 | -1 | 0.96 | 1 |
| *Diaporthe*-A47 | 2 | 0.004 | 1 | 0.15 | 0.05 | 0.06 | 1.48 | 0.43 | 1 | 1 | 0.16 | 0.06 | 0.1 | 1.62 | 0.34 | 1 |
| *Paramyrothecium*-A48 | 2 | 0.004 | 2 | 0 | 0.05 | 0.06 | -0.8 | 0.53 | 1 | 1 | 0.09 | 0.06 | 0.1 | 0.55 | 1 | 1 |
| *Cladosporium*-A49 | 2 | 0.004 | 2 | 0 | 0.05 | 0.06 | -0.8 | 0.49 | 1 | 1 | 0.16 | 0.06 | 0.1 | 1.69 | 0.32 | 1 |
| *Colletotrichum*-A50 | 2 | 0.004 | 2 | 0.02 | 0.05 | 0.06 | -0.5 | 1 | 1 | 1 | 0.09 | 0.06 | 0.1 | 0.54 | 1 | 1 |
| *Colletotrichum*-A51 | 2 | 0.004 | 2 | 0 | 0.05 | 0.06 | -0.8 | 0.85 | 1 | 1 | 0.09 | 0.06 | 0.1 | 0.49 | 1 | 1 |
| *Colletotrichum*-A52 | 2 | 0.004 | 2 | 0 | 0.05 | 0.06 | -0.8 | 0.44 | 1 | 2 | 0 | 0.06 | 0.1 | -1 | 0.96 | 1 |
| *Diaporthe*-A53 | 2 | 0.004 | 1 | 0.15 | 0.05 | 0.06 | 1.6 | 0.40 | 1 | 1 | 0.16 | 0.05 | 0.1 | 1.72 | 0.31 | 1 |
| *Hypoxylon*-A54 | 2 | 0.004 | 1 | 0.12 | 0.05 | 0.06 | 1.13 | 0.66 | 1 | 1 | 0.16 | 0.06 | 0.1 | 1.58 | 0.38 | 1 |
| *Calonectria*-A55 | 1 | 0.002 | 1 | 0 | 0.02 | 0.01 | -1.3 | 0.73 | 1 | 1 | 0.07 | 0.03 | 0 | 1.24 | 0.79 | 1 |
| *Colletotrichum*-A56 | 1 | 0.002 | 1 | 0.03 | 0.02 | 0.01 | 0.55 | 1 | 1 | 1 | 0.07 | 0.03 | 0 | 1.16 | 0.86 | 1 |
| Sarcopodium-A57 | 1 | 0.002 | 1 | 0.03 | 0.02 | 0.01 | 0.6 | 1 | 1 | 1 | 0.07 | 0.03 | 0 | 1.13 | 0.88 | 1 |
| *Diaporthe*-A58 | 1 | 0.002 | 1 | 0.03 | 0.02 | 0.01 | 0.62 | 1 | 1 | 1 | 0.07 | 0.03 | 0 | 1.18 | 0.83 | 1 |
| *Lasiodiplodia*-A59 | 1 | 0.002 | 1 | 0.03 | 0.02 | 0.01 | 0.95 | 0.62 | 1 | 1 | 0 | 0.03 | 0 | -0.8 | 1 | 1 |
| *Diaporthe*-A60 | 1 | 0.002 | 1 | 0.03 | 0.02 | 0.01 | 0.91 | 0.63 | 1 | 1 | 0 | 0.03 | 0 | -0.8 | 1 | 1 |
| *Starmerella*-A61 | 1 | 0.002 | 1 | 0.03 | 0.02 | 0.01 | 0.9 | 0.66 | 1 | 1 | 0 | 0.03 | 0 | -0.9 | 1 | 1 |
| *Diaporthe*-A62 | 1 | 0.002 | 1 | 0.03 | 0.02 | 0.01 | 0.56 | 1 | 1 | 1 | 0.07 | 0.03 | 0 | 1.19 | 0.83 | 1 |
| *Diaporthe*-A63 | 1 | 0.002 | 1 | 0 | 0.02 | 0.01 | -1.3 | 0.71 | 1 | 1 | 0 | 0.03 | 0 | -0.8 | 1 | 1 |
| *Lasiodiplodia*-A64 | 1 | 0.002 | 1 | 0.03 | 0.02 | 0.01 | 0.97 | 0.59 | 1 | 1 | 0 | 0.03 | 0 | -0.8 | 1 | 1 |
| *Diaporthe*-A65 | 1 | 0.002 | 1 | 0.03 | 0.02 | 0.01 | 0.91 | 0.60 | 1 | 1 | 0.07 | 0.03 | 0 | 1.26 | 0.78 | 1 |
| *Diaporthe*-A66 | 1 | 0.002 | 1 | 0.03 | 0.02 | 0.01 | 0.93 | 0.59 | 1 | 1 | 0.07 | 0.03 | 0 | 1.24 | 0.79 | 1 |
| *Diaporthe*-A67 | 1 | 0.002 | 1 | 0.03 | 0.02 | 0.01 | 0.9 | 0.63 | 1 | 1 | 0 | 0.03 | 0 | -0.8 | 1 | 1 |
| *Nigrospora*-A68 | 1 | 0.002 | 1 | 0 | 0.02 | 0.01 | -1.3 | 0.77 | 1 | 1 | 0.07 | 0.03 | 0 | 1.17 | 0.85 | 1 |
| *Diaporthe*-A69 | 1 | 0.002 | 1 | 0.03 | 0.02 | 0.01 | 0.93 | 0.61 | 1 | 1 | 0.07 | 0.03 | 0 | 1.16 | 0.85 | 1 |
| *Colletotrichum*-A70 | 1 | 0.002 | 1 | 0.03 | 0.02 | 0.01 | 0.57 | 1 | 1 | 1 | 0 | 0.03 | 0 | -0.8 | 1 | 1 |
| *Fusarium*-A71 | 1 | 0.002 | 1 | 0 | 0.02 | 0.01 | -1.2 | 0.78 | 1 | 1 | 0 | 0.03 | 0 | -0.8 | 1 | 1 |

| | | | | | | | | | | | | | | | | |
|---|---|---|---|---|---|---|---|---|---|---|---|---|---|---|---|---|
| Nectriaceae-A72 | 1 | 0.002 | 1 | 0 | 0.02 | 0.01 | -1.4 | 0.70 | 1 | 1 | 0 | 0.03 | 0 | -0.8 | 1 | 1 |
| *Lasiodiplodia*-A73 | 1 | 0.002 | 1 | 0 | 0.02 | 0.01 | -1.3 | 0.74 | 1 | 1 | 0.07 | 0.03 | 0 | 1.25 | 0.78 | 1 |
| *Fusarium*-A74 | 1 | 0.002 | 1 | 0 | 0.02 | 0.01 | -1.3 | 0.72 | 1 | 1 | 0.07 | 0.03 | 0 | 1.22 | 0.80 | 1 |
| *Nigrospora*-A75 | 1 | 0.002 | 1 | 0 | 0.02 | 0.01 | -1.3 | 0.72 | 1 | 1 | 0 | 0.03 | 0 | -0.8 | 1 | 1 |
| *Arthrinium*-A76 | 1 | 0.002 | 1 | 0 | 0.02 | 0.01 | -1.3 | 0.71 | 1 | 1 | 0 | 0.03 | 0 | -0.8 | 1 | 1 |
| *Daldinia*-A77 | 1 | 0.002 | 1 | 0 | 0.02 | 0.01 | -1.3 | 0.73 | 1 | 1 | 0.07 | 0.03 | 0 | 1.2 | 0.82 | 1 |
| *Didymella*-A78 | 1 | 0.002 | 1 | 0 | 0.02 | 0.01 | -1.3 | 0.74 | 1 | 1 | 0.07 | 0.03 | 0 | 1.17 | 0.84 | 1 |
| *Fusarium*-A79 | 1 | 0.002 | 1 | 0 | 0.02 | 0.01 | -1.3 | 0.71 | 1 | 1 | 0 | 0.03 | 0 | -0.8 | 1 | 1 |
| *Diaporthe*-A80 | 1 | 0.002 | 1 | 0 | 0.02 | 0.01 | -1.4 | 0.68 | 1 | 1 | 0.07 | 0.03 | 0 | 1.11 | 0.90 | 1 |
| *Colletotrichum*-A81 | 1 | 0.002 | 1 | 0.03 | 0.02 | 0.01 | 0.96 | 0.59 | 1 | 1 | 0 | 0.03 | 0 | -0.8 | 1 | 1 |
| *Diaporthe*-A82 | 1 | 0.002 | 1 | 0.03 | 0.02 | 0.01 | 0.6 | 1 | 1 | 1 | 0 | 0.03 | 0 | -0.8 | 1 | 1 |
| *Xylaria*-A83 | 1 | 0.002 | 1 | 0 | 0.02 | 0.01 | -1.3 | 0.73 | 1 | 1 | 0.07 | 0.03 | 0 | 1.18 | 0.84 | 1 |
| *Pestalotiopsis*-A84 | 1 | 0.002 | 1 | 0.03 | 0.02 | 0.01 | 0.95 | 0.59 | 1 | 1 | 0.07 | 0.02 | 0 | 1.37 | 0.70 | 1 |
| *Eidernor*-A85 | 1 | 0.002 | 1 | 0 | 0.02 | 0.01 | -1.3 | 0.74 | 1 | 1 | 0.07 | 0.03 | 0 | 1.26 | 0.78 | 1 |
| *Cylindrocladiella*-A86 | 1 | 0.002 | 1 | 0.03 | 0.02 | 0.01 | 0.93 | 0.61 | 1 | 1 | 0 | 0.03 | 0 | -0.8 | 1 | 1 |
| *Diaporthe*-A87 | 1 | 0.002 | 1 | 0.03 | 0.02 | 0.01 | 0.56 | 1 | 1 | 1 | 0 | 0.03 | 0 | -0.8 | 1 | 1 |
| *Diaporthe*-A88 | 1 | 0.002 | 1 | 0.03 | 0.02 | 0.01 | 0.62 | 1 | 1 | 1 | 0 | 0.03 | 0 | -0.8 | 1 | 1 |
| *Parasympodiella*-A89 | 1 | 0.002 | 1 | 0.03 | 0.02 | 0.01 | 0.9 | 0.68 | 1 | 1 | 0.07 | 0.02 | 0 | 1.27 | 0.77 | 1 |
| *Diaporthe*-A90 | 1 | 0.002 | 1 | 0 | 0.02 | 0.01 | -1.2 | 0.81 | 1 | 1 | 0 | 0.03 | 0 | -0.8 | 1 | 1 |
| *Xylaria*-A91 | 1 | 0.002 | 1 | 0 | 0.02 | 0.01 | -1.3 | 0.72 | 1 | 1 | 0.07 | 0.03 | 0 | 1.23 | 0.80 | 1 |
| *Neofusicoccum*-A92 | 1 | 0.002 | 1 | 0 | 0.02 | 0.01 | -1.3 | 0.76 | 1 | 1 | 0.07 | 0.03 | 0 | 1.26 | 0.78 | 1 |
| Xylariales-A93 | 1 | 0.002 | 1 | 0.03 | 0.02 | 0.01 | 0.89 | 0.65 | 1 | 1 | 0.07 | 0.03 | 0 | 1.17 | 0.85 | 1 |
| *Nemania*-A94 | 1 | 0.002 | 1 | 0.03 | 0.02 | 0.01 | 0.93 | 0.61 | 1 | 1 | 0.07 | 0.03 | 0 | 1.23 | 0.80 | 1 |
| *Colletotrichum*-A95 | 1 | 0.002 | 1 | 0.03 | 0.02 | 0.01 | 0.56 | 1 | 1 | 1 | 0 | 0.02 | 0 | -0.8 | 1 | 1 |
| *Robillarda*-A96 | 1 | 0.002 | 1 | 0.03 | 0.02 | 0.01 | 0.56 | 1 | 1 | 1 | 0 | 0.03 | 0 | -0.8 | 1 | 1 |

**Table S5** Pairwise comparisons of pathogen richness and overlap for the three focal tree species. Diagonal, gray cells show the observed OTU richness for each tree species. White cells show observed and estimated (bias-corrected Chao1 index) shared OTU richness between pairs of tree species, followed by estimated community compositional similarity based on the inverse of the Chao-adjusted, abundance-based dissimilarity index (zero indicates no shared species, one indicates identical communities). Black cells show pooled OTU richness for each pair of tree species.

| | ***A. excelsum*** | ***L. seemannii*** | ***C. elastica*** |
|---|---|---|---|
| ***A. excelsum*** | 56 | Obs. shared richness: 33<br>Est. shared richness (95% CI): 61 (41, 139)<br>Est. comm. sim.: 0.86 | Obs. shared richness: 37<br>Est. shared richness (95% CI): 76 (50, 161)<br>Est. comm. sim.: 1 |
| ***L. seemannii*** | 77 | 54 | Obs. shared richness: 37<br>Est. shared richness (95% CI): 57 (43, 101)<br>Est. comm. sim.: 0.90 |
| ***C. elastica*** | 84 | 82 | 65 |

**Methods S1** Estimated taxonomic placement and nomenclature assignment for fungal isolates.

We estimated the taxonomic placement of the 543 fungi isolated from symptomatic leaves by querying all sequences against the Full UNITE+INSD dataset for Fungi (v.21.04.2024; Abarenkov et al., 2024). Sequences in the UNITE database are clustered into hypothesized species-level groups based on sequence similarity thresholds ranging from 97–100% (Species Hypotheses, SHs; Kõljalg et al., 2013; Robbertse et al., 2017; Nilsson et al., 2018). Each SH has a unique accession code. We implemented BLASTN (Altschul et al., 1990) in Python with default parameters (blastn -query Spear.fasta -task blastn -db uniteDB -out Python_blastout.txt -evalue 10 -outfmt ‘6 qseqid pident qcovs evalue bitscore length sallseqid’ -max_target_seqs 1 -num_threads 16). We queried all SH numbers against the web-based UNITE database (Nilsson et al., 2018) to obtain accurate and up-to-date taxonomic assignments. When an isolate could not be assigned to genus level based on the taxonomic annotation associated with its best-matching SH, the corresponding sequence was queried against GenBank for further identification (Benson et al., 2012). While no single percent sequence similarity threshold is appropriate for OTU clustering given taxon-specific intra- and interspecific variability, we used 99% sequence similarity to cluster OTUs because: (1) it accounts for some sequencing error; (2) a lower percent similarity is too relaxed for species delimitation for some fungi; and (3) we are making statements about specificity so we adopted a cautious threshold that splits rather than lumps (Nilsson et al., 2008; Garnica et al., 2016). Because our threshold (99%) often differed from that used for SHs, multiple, distinct OTUs in our study sometimes share the same SH accession code. For certain groups of fungi, such as Trichoderma, UNITE SHs erroneously include distinct species (Robbertse et al., 2017; Lücking et al., 2020).
